## Supplementary material for "Declining cellular stress tolerance links protective capacity loss to abrupt failure and aging": Code: main.tex

\documentclass[a4paper,11pt]{article}
\usepackage[english]{babel}
\usepackage[utf8]{inputenc}
\usepackage[T1]{fontenc}
\usepackage{lmodern}
\usepackage{amsmath,amssymb}
\usepackage{booktabs}
\usepackage{array}
\usepackage{multirow}
\usepackage[margin=2.5cm]{geometry}
\usepackage{graphicx}
\usepackage{xcolor}
\usepackage{caption}
\usepackage[super,sort&compress,comma]{natbib}
\usepackage{hyperref}
\usepackage{parskip}

\graphicspath{{figures/}}
\captionsetup{font=small,labelfont=bf}
\setlength{\parindent}{0pt}


% Notation
\newcommand{\bo}{b_{o}}
\newcommand{\bfail}{b_{f}}
\newcommand{\acrit}{a_{\mathrm{crit}}}
\newcommand{\Rpeak}{R^{*}_{\mathrm{peak}}}
\newcommand{\Da}{D_{\mathrm{a}}}
\newcommand{\Df}{D_{\mathrm{f}}}
\newcommand{\ka}{k_{\mathrm{a}}}
\newcommand{\kf}{k_{\mathrm{f}}}
\newcommand{\abar}{\bar a}
\newcounter{supnote}
\newcommand{\supnote}[1]{\refstepcounter{supnote}\subsection*{Supplementary Note \thesupnote: #1}}

\title{\textbf{Declining cellular stress tolerance links protective capacity loss to abrupt failure and aging}}
\author{Jule Sophia Grote\textsuperscript{1,2}, Taisiia Morozova\textsuperscript{3}, Nicola Pietro Montaldo\textsuperscript{4,5}, Hilde Loge Nilsen\textsuperscript{4,5},\\
Marija Cvijovic\textsuperscript{1,2}, Annikka Polster\textsuperscript{3,4,*}\\[1em]
\small \textsuperscript{1}University of Gothenburg, Department of Mathematical Sciences, 412 96 Gothenburg, Sweden\\
\small \textsuperscript{2}Chalmers University of Technology, Department of Mathematical Sciences, 412 96 Gothenburg, Sweden\\
\small \textsuperscript{3}Chalmers University of Technology, Department of Life Sciences, 412 96 Gothenburg, Sweden\\
\small \textsuperscript{4}Department of Microbiology, Oslo University Hospital and University of Oslo, Oslo, Norway\\
\small \textsuperscript{5}Cresco Centre for Embryology and Healthy Development, Oslo, Norway\\[0.5em]
\small \textsuperscript{*}Corresponding author: annikka@chalmers.se}
\date{}

\begin{document}
\maketitle

\begin{abstract}
To investigate how gradual cellular deterioration leads to sudden failure and age-dependent mortality, we analyse a minimal model coupling stress protection, damage accumulation and repair. An inducible stress buffer with irreversibly declining capacity protects a biphasic damage–repair system whose efficiency depends on remaining capacity. While resting damage stays nearly constant, stress tolerance has two regimes: set by damage escalation and stable in young cells, and equal to the margin between resting buffer activation and overload threshold in older cells, declining linearly with capacity to a point of no return. This mechanistically explains the linearly declining vitality assumed by Strehler–Mildvan theory. With exponentially distributed stress amplitudes, the model can produce a Gompertz–Makeham hazard whose constant and exponential terms reflect these regimes, and reproduce the Strehler–Mildvan correlation. Recovery from small perturbations gives no warning when buffer overload precedes repair failure. Impairing repair alters the late-life tail differently for intrinsic and damage-driven capacity loss.
\end{abstract}

% =====================================================================
\section{Introduction}

Aging is accompanied by a progressive decline in the ability of cells and organisms to withstand stress\cite{lopezotin2023,kirkwood2005}. Decline in stress resistance does not necessarily produce a corresponding loss of function: in \emph{Caenorhabditis elegans} (\emph{C.~elegans}), the inducibility of protective stress responses, that is, the ability to upregulate them when challenged, collapses in early adulthood, long before widespread functional decline\cite{benzvi2009}. Cells can remain functionally stable for long periods and then deteriorate rapidly, as in the sharp entry into senescence of replicatively aging yeast cells\cite{fehrmann2013,li2020}. How can function remain stable while the ability to survive the next challenge disappears?

Molecular biomarkers quantify biological age with increasing precision\cite{horvath2013,levine2018,lu2022,belsky2022,oh2023}, but predictive performance does not identify mechanism, and substantial components of epigenetic aging signals can arise from stochastic variation\cite{meyer2024,tong2024}. A complementary view treats aging as a loss of resilience, the ability to recover from perturbations\cite{ukraintseva2021,scheffer2018}. Longitudinal human data show lengthening recovery times with age\cite{pyrkov2021}, consistent with critical slowing down, the slower relaxation expected as a system approaches a bifurcation\cite{scheffer2009,kuehn2011}. Mathematically, a bifurcation is a qualitative change in a system's dynamics, such as the loss of a stable state, caused by a change in its parameters. Critical slowing down is not universal, however: it is absent before noise-induced transitions and when the variable undergoing the transition is not the one being observed\cite{ashwin2012,ditlevsen2010,boettiger2012}.

At the population level, the oldest mechanistic explanation of the Gompertz law\cite{gompertz1825} is that of Strehler and Mildvan\cite{strehler1960}: vitality declines linearly with age, and death occurs when a random challenge with an exponentially distributed (Boltzmann-like) magnitude exceeds the remaining vitality. Related formulations treat death as a barrier-crossing or first-passage event of a declining vitality\cite{sacher1962,anderson2000,weitz2001}, and two-process vitality models fitted to human data separate intrinsic loss of vitality from extrinsic challenges\cite{li2013,li2015}. Other mechanisms for Gompertz mortality include loss of redundancy\cite{gavrilov2001}, damage propagation in networks\cite{farrell2016}, saturating removal of senescent cells\cite{karin2019} and loss of stability in regulatory networks\cite{kogan2015}. In the Strehler--Mildvan lineage, the linear decline of vitality is an assumption. What cellular process would produce it, and what it would look like at the level of damage and repair, remain open.

Several features of cellular stress responses suggest where such a decline could come from. Protective responses are induced rather than constitutively maximal, as for heat-shock chaperones\cite{richter2010}, and their inducibility declines with age\cite{benzvi2009}. Responses to damage are nonlinear: moderate challenges stimulate protection, whereas severe damage overwhelms the protective response\cite{calabrese2017}. Protection and repair draw on shared, finite resources such as protein quality-control capacity and NAD\textsuperscript{+}-dependent metabolism\cite{labbadia2015,verdin2015}. Cellular vulnerability may therefore depend less on how much damage is present than on the remaining capacity of the systems that contain it, a view related to network theories in which damage to maintenance systems drives aging\cite{kowald1996}.

Here we analyse a minimal four-variable model in which an inducible stress buffer protects cells from damage. This buffer becomes activated in response to stress, and its maximum capacity gradually and irreversibly declines with age. The model also includes a damage--repair system, in which damage can accumulate or be repaired, and the efficiency of repair depends on the remaining buffer capacity. We show that the level of damage under normal conditions changes very little with age, even as the cell becomes increasingly vulnerable to stress. In older cells, stress tolerance is determined by the difference between the buffer's activation level under normal conditions and the level at which it becomes overloaded. This difference represents how much additional stress the cell can tolerate before the buffer becomes overwhelmed; it decreases linearly over time. The model thereby provides a cellular mechanism for the linear decline in vitality that Strehler–Mildvan theory assumes. Combined with exponentially distributed challenges, as in that theory, it yields a Gompertz–Makeham hazard whose two terms can be computed from cell-level quantities, and it identifies the conditions under which recovery time does or does not warn of failure.

% =====================================================================
\section{Results}

We analyse an ODE model of a single cell described by four variables: activated stress buffer, remaining buffering capacity, accumulated damage, and repair activity (Fig.~\ref{fig:model}). The cell is continuously exposed to background stress, with occasional additional stress events. The buffer protects the cell by absorbing stress, while the repair system removes accumulated damage. Buffering capacity declines gradually and irreversibly over time, both intrinsically and through accumulated damage, and the efficiency of repair depends on the capacity that remains. Our model describes how these processes interact and under which conditions the cell maintains a stable state or undergoes irreversible failure. The full mathematical formulation is given in Methods.

\subsection{Recovery and failure in the damage--repair subsystem}

To understand how cellular failure occurs, we first examine the damage--repair subsystem separately. For this step of the analysis, we assume a constant rate of damage generation $G$ and full buffering capacity (Fig.~\ref{fig:model}; Methods). This identifies the conditions under which repair can compensate for damage and maintain a stable state, and when damage instead increases uncontrollably. We then use these results to understand how declining buffering capacity eventually leads to failure.

Target repair $R^*(D)$ is biphasic: it rises with damage, peaks at $\Rpeak = 113.6$ at $D = 100.6$, and declines as repair fails at high damage. For $G$ below the peak, $G = R^*(D)$ has two solutions (Fig.~\ref{fig:fixedpoints}a). Without stress events, damage is generated at the resting damage generation $G_0 = (1-c)S_0 = 10$, the part of background stress that the buffer does not absorb (Methods). At this rate the stable resting state lies at $D = 46.0$ and the unstable saddle at $D = 114.8$. The saddle is the critical damage level separating recovery from failure. Below it, repair reduces damage and returns the cell to its resting state; above it, damage increases uncontrollably because repair can no longer compensate for its generation. This threshold arises from the balance between damage generation and repair and is not imposed in advance. It differs from the repair-failure midpoint ($\Df = 110$), which describes where repair efficiency begins to decline strongly. As $G$ increases, the two equilibria merge in a saddle-node bifurcation at $G = \Rpeak$ (Supplementary Fig.~\ref{fig:Sthresholds}c). Because repair responds with a delay, the boundary between recovery and runaway is not a single damage value but a curve in the plane of damage and repair, which passes through the saddle (Supplementary Fig.~\ref{fig:Sthresholds}a): a cell whose repair is already elevated can recover from damage above the saddle, and a cell whose repair is still low can fail from damage slightly below it.

\subsection{Two capacity thresholds and ageing without stress events}

The damage--repair system loses its resting state when damage generation exceeds the capacity of repair. We now ask how the gradual decline in buffering capacity brings the cell to this point. Buffering capacity $B$ decreases irreversibly through intrinsic loss, accumulated damage and buffer overload. As capacity decreases, the buffer is overloaded more easily, and repair becomes less effective. We therefore follow the resting states as the remaining fraction of capacity,
\begin{equation}
b = \frac{B}{B_0},
\end{equation}
decreases, and identify two critical levels of capacity: one at which the buffer becomes overloaded even under normal conditions, and one at which the repair system can no longer maintain a stable level of damage. Both appear as crossings of two rates in Fig.~\ref{fig:fixedpoints}b.

The first threshold,
\begin{equation}
\bo = \frac{c\,S_0}{\theta\,B_0} = 0.3125,
\end{equation}
is reached when the buffer becomes overloaded under normal background stress, without any additional stress events. Under background stress alone the activated buffer settles at the resting buffer activation $X = cS_0$, which does not change with capacity, whereas the overload threshold $\theta B$ falls with capacity. Their difference, the buffer reserve $\theta B - cS_0$ (shaded in Fig.~\ref{fig:fixedpoints}b), vanishes at $\bo$. Once this happens, overload causes further loss of capacity; as capacity decreases, overload becomes more severe, and the loss accelerates until capacity reaches zero. The second threshold, $\bfail = 0.179$, concerns the damage--repair system. At this point, the stable and unstable damage equilibria merge in a saddle-node bifurcation, and the cell can no longer maintain a stable level of damage. This threshold exists and is unique for any parameter values for which the young cell has a resting state, because the maximal repair rate $f(b)\,\Rpeak(1)$ increases with capacity while resting damage generation cannot increase with capacity; $\bfail$ is the capacity at which the two curves cross (Fig.~\ref{fig:fixedpoints}b; Supplementary Note~\ref{note:thresholds}). Which threshold is crossed first also follows without simulation: $\bo > \bfail$ holds exactly when repair can still exceed resting damage generation at the moment the buffer starts to be overloaded at rest,
\begin{equation}
\bo > \bfail \quad\Longleftrightarrow\quad f(\bo)\,\Rpeak(1) > (1-c)\,S_0
\label{eq:regime}
\end{equation}
(Supplementary Note~\ref{note:thresholds}); for the parameters in Table~\ref{tab:params}, $61.9 > 10$. Because $\bo > \bfail$, the buffer becomes overloaded at rest before the damage--repair system loses stability. Once the cell crosses $\bo$, capacity continues to decline until it passes $\bfail$, where stable repair is lost. Since buffering capacity cannot recover, crossing $\bo$ is a point of no return for the cell.

Without stress events, the cell fails at $t = 840$ (Fig.~\ref{fig:fixedpoints}c). Resting damage increases only slightly, from 46.0 to 52.4 by $t = 800$, and gives little indication of the approaching failure. Along the way it stays within 0.1 of the frozen-capacity resting state $D_s(b(t))$ (Supplementary Fig.~\ref{fig:Sthresholds}b), which confirms that capacity changes slowly enough for the frozen-capacity analysis to apply. Buffering capacity, in contrast, decreases almost linearly from the beginning and reaches $\bo$ at $t = 807$, 33 time units before failure; $B$ reaches zero at $t = 831$. Declining capacity can therefore indicate approaching failure while the damage level is still nearly unchanged.

\subsection{Stress tolerance is the lower of two thresholds}

As buffer capacity declines, resting damage remains nearly constant. How declining capacity affects the ability of the cell to handle additional stress, its stress tolerance, is a separate question. To quantify stress tolerance, we considered cells at different relative capacities $b$; for example, $b = 0.6$ means that the cell retains 60\% of its original capacity. We applied a single additional stress event, modelled as a Gaussian pulse of width $\sigma = 3$ and amplitude $a$, and determined the critical amplitude $\acrit$, the smallest amplitude that causes failure. During this test we suspended the gradual loss of capacity through intrinsic loss and accumulated damage, to isolate the effect of the stress event itself (Methods). For every test we recorded how the cell failed (Supplementary Table~\ref{tab:S1}).

A pulse can cause failure in two ways, each with its own threshold amplitude, and $\acrit$ is the lower of the two (Fig.~\ref{fig:tolerance}a).

\emph{Damage escalation.} The buffer responds to a pulse with the delay $\tau = 15$, which is long compared with the pulse width, so most of the pulse is converted directly into damage. Repair is induced but lags behind damage. After a pulse just below the threshold, repair catches up and damage returns to rest; after a pulse just above it, damage reaches the range in which repair fails, repair collapses and damage runs away (Fig.~\ref{fig:tolerance}b). This threshold depends little on capacity. The stress absorbed by the buffer is $\min(X, B)$, and the activated buffer $X$ follows stress, not capacity: as long as the buffer is not exhausted, a cell with more capacity does not absorb more of the pulse. This requires that the buffer is slow compared with the pulse: at $b = 1$, a pulse just below the threshold raises $X$ only from 10 to 27, below both $B$ and the overload threshold $\theta B = 32$, so the young cell loses no capacity. A faster buffer behaves differently (Supplementary Note~\ref{note:tau}). Maximal repair is also nearly unaffected at high capacity ($f(0.75) = 0.983$). Between $b = 1$ and $b = 0.775$, $\acrit$ falls only from 102.0 to 100.4.

\emph{Buffer collapse.} During the pulse, the activated buffer also exceeds the overload threshold $\theta B$, and capacity is lost (Fig.~\ref{fig:tolerance}c). If capacity stays above $\bo$, the loss stops after the pulse and the cell continues with less capacity. If the pulse pushes capacity below $\bo$, background stress alone overloads the buffer, capacity falls to zero, repair is lost because it depends on capacity, and damage runs away. At that point damage has nearly returned to its resting level (peak damage during the pulse 81 at $b = 0.6$, against a saddle at 115): the cell does not fail from the damage caused by the pulse, but because the pulse has used up its buffer reserve. The threshold for this route is
\begin{equation}
\acrit(b) = A\,(b - \bo), \qquad A = 225.0,
\label{eq:acrit}
\end{equation}
that is, proportional to the buffer reserve $\theta B - cS_0 = \theta B_0(b - \bo)$ (Fig.~\ref{fig:fixedpoints}b). A pulse uses up reserve in proportion to its amplitude, so a reserve twice as large requires a pulse twice as large. Formally, measured from rest, the buffer dynamics during a pulse depend only on the pulse amplitude and the reserve and are positively homogeneous of degree one in these two quantities, and failure occurs when, and only when, the reserve is driven below zero (Methods; Supplementary Note~\ref{note:lineartol}). The relation is exact for the piecewise-linear overload term: the fitted intercept equals $\bo$ to five decimal places, deviations from the line are below $0.001$, and simulating the buffer equations alone, without damage and repair, gives the same critical amplitudes to two decimal places.

Which threshold is lower depends on capacity. In young cells the reserve is large; using it up would require a pulse of up to $A(1 - \bo) \approx 155$, and damage escalation, at about 102, occurs first. The two thresholds cross at $b = 0.753$. This crossing point depends on how fast the buffer is induced: a faster buffer is overloaded more by the same pulse, which lowers $A$ and moves the crossing towards $b = 1$, and for $\tau \le 5$ buffer collapse is the lower threshold at every capacity (Supplementary Note~\ref{note:tau}). Below this capacity the reserve is so small that a pulse smaller than the escalation threshold already exhausts it, and $\acrit = A(b - \bo)$, which reaches zero at $\bo$. Tolerance in older cells is therefore not a property of damage or repair at all. It is the headroom between resting buffer activation and the overload threshold.

Without stress events, capacity declines almost linearly with age (Fig.~\ref{fig:tolerance}a, top axis). $\acrit$ therefore stays within 2\% of its initial value until $t \approx 300$, when $b$ falls below 0.753, then declines linearly at $\gamma = 0.193$ per time unit and reaches zero at $t = 807$, when $b$ reaches $\bo$. Resting damage and the location of the saddle change little over the same period (Supplementary Table~\ref{tab:S2}).

The dependence of repair on capacity is what makes buffer collapse lethal. If repair did not depend on capacity ($f \equiv 1$), the critical amplitude would fall only from 102.0 to 88.5 between $b = 1$ and $b = 0.32$ (Supplementary Fig.~\ref{fig:S7}c), because with $B = 0$ damage generation rises only to $S_0 = 20$, still well below the peak repair rate.

\paragraph{Robustness to the overload function.}
We tested whether the linear decline of tolerance depends on the form of the overload term by replacing the piecewise-linear overload with a softplus function of width $w$ (Methods). Unlike the piecewise-linear form, the softplus allows some capacity loss even below the overload threshold. This preserves the two regimes and the near-linear decline of tolerance but removes exact linearity (Supplementary Fig.~\ref{fig:S7}c). With $w = 1$, $\acrit$ falls from 97.1 at $b = 0.75$ to 36.0 at $b = 0.5$ and reaches zero between $b = 0.5$ and $0.4$, because sub-threshold overload now adds loss at rest; event-free failure moves from 840 to 772. With $w = 2$ the decline is strongly curved and event-free failure moves to 656. The exact form $A(b - \bo)$ is thus a property of the threshold-linear overload, while a monotone, approximately linear loss of tolerance is robust.

\subsection{Event-driven failure and stress history}

We next examined how individual stress events cause failure, and whether their timing and frequency matter. Our model has three routes to failure: chronic failure, acute damage escalation, and stress-induced buffer collapse (Fig.~\ref{fig:fixedpoints}c and Fig.~\ref{fig:routes}a,b). Without stress events, capacity declines until it crosses $\bo$ and the buffer collapses (chronic route, Fig.~\ref{fig:fixedpoints}c). A stress event is lethal when its amplitude exceeds the critical amplitude at the cell's current age, and which route follows depends on which of the two thresholds is exceeded (Fig.~\ref{fig:tolerance}a). In a young cell, a large event exceeds the escalation threshold ($a = 110$ at $t = 150$, where $\acrit = 101$; Fig.~\ref{fig:routes}a). Repair is induced but cannot keep pace, damage crosses the saddle while the pulse is still under way ($t = 149$), repair fails, and the cell dies at $t = 151$ with its capacity almost unchanged (acute damage escalation). In an older cell, a moderate event exceeds the collapse threshold ($a = 85$ at $t = 400$, where $\acrit = 80$; Fig.~\ref{fig:routes}b). Damage stays well below the saddle during the pulse (peak 91, saddle 115), but the overload pushes capacity below $\bo$ ($t = 412$). The buffer then empties ($t = 417$), repair is lost, damage crosses the saddle at $t = 418$, and the cell dies at $t = 428$ (stress-induced buffer collapse). In between, damage falls briefly below its resting level (to 38, against 46), because the buffer remains activated after the pulse and absorbs more than background stress while repair is still induced. The second and third routes differ in mechanism; the third is the chronic route triggered early by a stress event. How failures divide between the two event-driven routes depends on the induction time of the buffer. A faster buffer is overloaded by events, so stress-induced buffer collapse becomes more frequent; a slower buffer lets most of an event through as damage, so acute damage escalation becomes more frequent (in cohorts under random stress events, buffer collapse caused 86\% of failures before $t = 300$ at $\tau = 1$, 17\% at $\tau = 15$ and none at $\tau \ge 30$). The chronic route does not depend on $\tau$, because at rest $X = cS_0$; event-free failure occurs at $t = 840$ for every $\tau$ (Supplementary Note~\ref{note:tau}).

Because capacity cannot regenerate, outcomes depend on stress history (Fig.~\ref{fig:routes}c,d). Six pulses of equal area caused acute failure when narrow ($\sigma = 1$, failure at $t = 100$) but were survived when broader ($\sigma = 3$, 9 and 27); they then advanced chronic failure from 840 to $t = 832$, 817 and 812. These survived pulses removed no capacity through overload; the advance comes entirely from damage-dependent erosion. All four series add the same amount of damage generation, $(1-c)$ times the pulse area, but after a narrow pulse strongly induced repair pushes damage below its resting level and compensates much of the excess, whereas broad pulses keep damage slightly elevated for longer (integrated excess damage per pulse 54 for $\sigma = 3$ and 225 for $\sigma = 27$). Six pulses of amplitude 60 spaced four time units apart caused failure at $t = 113$. The same pulses were survived when spaced 60 units apart, but when spaced 150 units apart the later pulses arrived after tolerance had fallen below 60, and the cell failed at $t = 574$.

\subsection{Recovery time does not track the loss of stress tolerance}

We next asked whether the recovery time of a cell after a small disturbance provides an early warning of failure, that is, whether recovery becomes slower as stress tolerance decreases. With capacity frozen, we perturbed resting cells at different capacities by an instantaneous increase of damage by two units (damage perturbation) and measured the recovery time, the time after which the deviation of damage from its resting value stays below 5\% of the perturbation (Methods). In the reference model ($K = 0.3$), buffer overload precedes repair failure ($\bo > \bfail$, overload-first regime), and recovery does not signal the loss of tolerance (Fig.~\ref{fig:recovery}a; Supplementary Table~\ref{tab:S2}). The recovery time rose only from 3.7 at full capacity to 4.0 at $b = 0.318$, just above $\bo$, an increase of 8\%, while $\acrit$ fell from 102 to 1.1 over the same range. A small stress pulse ($a = 2$), which also involves the buffer, gave the same result: the time for damage to return to rest stayed at 6.2.

Linear analysis explains this (Supplementary Note~\ref{note:recovery}). Because repair is switched off quickly when damage falls, repair follows its target closely on the way back to rest, and the deviation of damage decays at a rate close to the slope $R^{*\prime}$ of the repair target at the resting state; the relaxation time $1/|\mu|$ is 0.83 at full capacity. This slope changes little above $\bo$ (from 0.92 to 0.85) and falls to zero only at the repair saddle-node $\bfail$. The reason is structural: in the overload-first regime, chronic failure is the collapse of $B$ after it crosses $\bo$. $B$ has no equilibrium to lose stability, and the variables used to measure recovery ($D$ and $R$) are not the ones undergoing the transition. This is a known limitation of critical slowing down as an early-warning signal\cite{ashwin2012,ditlevsen2010,boettiger2012}.

The result depends on the order of the two thresholds (Fig.~\ref{fig:recovery}d). When repair depends more strongly on capacity ($K = 0.65$, giving $\bfail = 0.346 > \bo$), chronic failure occurs through the repair saddle-node, at $t = 706$ without stress events. Recovery then slows before failure: the recovery time rises from 3.7 to 31 between $b = 1$ and $b = 0.351$ (after a small stress pulse, from 6.2 to 19.6), while $\acrit$ falls from 102 to 2.6 (Fig.~\ref{fig:recovery}b). The slowing, however, comes late (Fig.~\ref{fig:recovery}c). At $b = 0.5$, tolerance has already fallen by 70\% while recovery is only 24\% slower, and recovery becomes twice as slow only when about 13\% of the initial tolerance remains. The reason is that the slope of the repair target at the resting state, which sets the recovery time, does not depend on capacity directly: it depends only on where resting damage lies on the repair target, and resting damage moves towards the peak only close to $\bfail$ (Supplementary Note~\ref{note:recovery}). Whether recovery dynamics report cellular vulnerability at all is therefore a property of the parameter regime, not of our model class, and even where they do, they report it late. The boundary between the regimes is given by Eq.~\ref{eq:regime}: buffer overload comes first as long as maximal repair, at the capacity where overload begins, still exceeds resting damage generation. With the other parameters fixed, this holds at $S_0 = 20$ for $K$ below about 0.58 (Fig.~\ref{fig:recovery}d).

In the overload-first regime, the quantity that does track tolerance is the absolute buffer reserve $\theta B - cS_0$. Resting buffer utilization $u = X/B$ is informative only through this reserve: at rest $X = cS_0$ is constant, so $u$ is a rescaling of $1/b$ and carries no information beyond capacity itself. Slower recovery is therefore not always a reliable warning of cellular failure.

\subsection{Gompertz--Makeham mortality arises from the loss of stress tolerance}

So far we have examined individual cells. We now turn to a population of cells exposed to random stress events and ask how differences in lifespan produce an age-dependent failure rate (hazard), and whether this rate follows the Gompertz--Makeham law\cite{gompertz1825,makeham1860}
\begin{equation}
h(t) = h_M + h_0\,e^{\beta t},
\label{eq:gm}
\end{equation}
which describes mortality in humans and many laboratory organisms by an age-independent term $h_M$ and a term that rises exponentially with age at rate $\beta$. None of our model's parameters and none of the stress statistics change with age, so any age dependence of the hazard must arise from the decline of capacity. We simulated 1,500 cells under Poisson stress events (rate $r = 0.02$, exponentially distributed amplitudes with mean $\abar = 25$, $\sigma = 3$) and fitted parametric hazard models to individual lifespans by maximum likelihood, with right censoring at $t = 3{,}000$ (Methods).

Our model produced a strongly age-dependent hazard (Fig.~\ref{fig:survival}a,b): median lifespan 583 (interquartile range 425 to 686), coefficient of variation 0.37, and no survivor beyond $t = 838$. Gompertz--Makeham was the preferred model, ahead of Gompertz ($\Delta\mathrm{AIC} = 81$), logistic (Perks; $\Delta\mathrm{AIC} = 83$) and Weibull ($\Delta\mathrm{AIC} = 590$), with Gompertz rate $\beta = 0.0084$ (95\% bootstrap CI 0.0079 to 0.0090) and Makeham constant $h_M = 3.7\times10^{-4}$ ($2.9$ to $4.6\times10^{-4}$). The logistic fit converged to the Gompertz form, so the hazard shows no sign of levelling off.

The two terms follow from the two tolerance thresholds (Fig.~\ref{fig:tolerance}a). An event is lethal when its amplitude exceeds the current tolerance, which for exponentially distributed amplitudes happens with probability $e^{-\acrit/\abar}$, so
\begin{equation}
h(t) \approx r\,\exp\!\left[-\frac{\min\{a_D,\; A\,(b(t) - \bo)\}}{\abar}\right],
\label{eq:hazard}
\end{equation}
where $a_D \approx 102$ is the damage-escalation threshold. In young cells, tolerance is set by $a_D$, which hardly depends on capacity, and the hazard is constant at $r\,e^{-a_D/\abar}$: this is the Makeham term. Once the buffer-collapse threshold falls below $a_D$, at $b = 0.753$ ($t \approx 300$), tolerance declines linearly with age, $A(b(t) - \bo)$ with $b(t) \approx 1 - t/T_b$, where $T_b = 1167$ is the time scale of capacity loss. The hazard then rises exponentially at rate $\beta = A/(T_b\,\abar) = \gamma/\abar$: this is the Gompertz term (Fig.~\ref{fig:survival}b,c).

This explanation can be tested directly, because the two thresholds correspond to two causes of failure (Fig.~\ref{fig:survival}b). We classified each failure as buffer collapse if the buffer was empty at failure ($B < 0.05\,B_0$) and as damage escalation otherwise. Damage escalation caused 97\% of failures before $t = 150$, and buffer collapse caused 62\% of failures between $t = 300$ and 450 and 83 to 89\% thereafter (73\% overall). The hazard of failure by damage escalation stayed between $3.5$ and $6.8\times10^{-4}$ up to $t = 650$ (mean $4.6\times10^{-4}$), of the same order as the predicted Makeham constant $r\,e^{-a_D/\abar} = 3.4\times10^{-4}$, and rose only at the oldest ages, when earlier events had weakened the cells. The hazard of failure by buffer collapse rose exponentially. The Makeham term is therefore the rate of acute damage escalation, and the Gompertz term the rate of stress-induced buffer collapse.

Quantitatively, the predicted Gompertz rate is 0.0077 (fitted 0.0084) and the predicted Makeham constant $3.4\times10^{-4}$ (fitted $3.7\times10^{-4}$). The predicted initial Gompertz hazard $r\,e^{-A(1-\bo)/\abar} = 4.1\times10^{-5}$ is less well matched (fitted $2.9\times10^{-5}$), because in the fit this parameter and the rate compensate each other. The predicted hazard is 16 to 48\% lower than the fitted one, most around the transition at $t \approx 300$, and the predicted median lifespan is 632 instead of 583. The approximation counts only single events that exceed the tolerance of the event-free trajectory, whereas in the simulations 30\% of the failures at capacities above 0.753 and 19\% of those below it followed an event that would not have been lethal on its own, because an earlier event had raised damage or removed capacity. At the oldest ages the prediction levels off at $h = r$, the rate at which events arrive, because once tolerance is close to zero every event is lethal. The approximation therefore predicts the Makeham constant and the Gompertz rate to within 10\% but underestimates the level of the hazard. A pure Gompertz fit, as often applied to data, gives a doubling time of 112 (95\% CI 107 to 118); it is biased by the Makeham phase and does not measure the rate of tolerance loss.

\paragraph{Robustness.} The Gompertz--Makeham shape persisted with a smooth overload function ($w = 1$; Gompertz--Makeham rate 0.0107, $\Delta\mathrm{AIC}$ to Gompertz 140). With non-exponential amplitude distributions of the same mean, the exponential increase of the hazard remained, with similar rates (gamma with shape 2: 0.0091; half-normal: 0.0085), but the constant Makeham term became much smaller. Gompertz--Makeham was still preferred for gamma amplitudes ($\Delta\mathrm{AIC}$ to Gompertz 7), whereas for half-normal amplitudes the Makeham term vanished and the pure Gompertz model fitted best ($\Delta\mathrm{AIC} = 2$; Supplementary Fig.~\ref{fig:Spopulation}). This is expected: the Makeham term comes from rare events that exceed the damage-escalation threshold of about 100, four times the mean amplitude, and such events are rarer under distributions with lighter tails. The analytic correspondence between tolerance loss and the Gompertz rate is exact only for exponentially distributed amplitudes. Finally, the derivation assumes that buffer overload comes first ($\bo > \bfail$). In a population in the other regime ($K = 0.65$), Gompertz--Makeham was still the preferred model ($\beta = 0.0098$, $\Delta\mathrm{AIC}$ to Gompertz 79), but almost all failures were damage escalations (97\%) at a median capacity of 0.51 (Supplementary Note~\ref{note:thresholds}). The Gompertz--Makeham form is thus not tied to buffer collapse, but its decomposition into two causes of failure holds only in the overload-first regime.

\paragraph{Speed of the buffer response.} The constant term requires that, in young cells, damage escalation is reached at a smaller amplitude than buffer collapse, $a_D < A(1 - \bo)$. Whether this holds depends on how fast the buffer is induced relative to the duration of stress events (Supplementary Note~\ref{note:tau}). With $\tau = 15$ and $\sigma = 3$ the buffer barely responds during a pulse; it is not overloaded, and most of the pulse becomes damage. A faster buffer follows the pulse, is strongly overloaded and loses much capacity in a single event, so $A$ falls (125 at $\tau = 3$), the collapse threshold of a young cell drops below the escalation threshold, and tolerance declines linearly from the start. In cohorts with identical stress histories, the Makeham term vanished for $\tau \le 8$, where the pure Gompertz model fitted as well as Gompertz--Makeham or better, whereas for $\tau \ge 15$ Gompertz--Makeham was clearly preferred ($\Delta\mathrm{AIC}$ to Gompertz 81 at $\tau = 15$ and 940 at $\tau = 50$). The Gompertz rate predicted from the slope, $\beta = A(\tau)/(T_b\,\abar)$, matched the fitted rate to within 17\% for all $\tau$. In our model, the Makeham term is therefore the signature of stress events that are faster than the induction of protection.

\subsection{Capacity-dependent repair is required for age-dependent failure}

The derivation shows that the Gompertz term comes from the linear loss of tolerance in the buffer-collapse regime, which requires that buffer collapse is lethal. To test this, and to identify which part of our model produces the age dependence, we switched off the two links between capacity and the damage side, capacity-dependent repair ($f \equiv 1$) and damage-dependent erosion ($\varphi = 1$), separately and together, at the same initial rate of capacity loss, with identical random stress histories in all four cohorts (Table~\ref{tab:components}). Removing damage-dependent erosion left the survival statistics essentially unchanged (median lifespan 597 instead of 583, Gompertz--Makeham rate 0.0082 instead of 0.0084). Removing capacity-dependent repair made the hazard almost age-independent (Gompertz--Makeham rate 0.0003 per time unit; Fig.~\ref{fig:survival}d): a logistic hazard that levels off fitted best, the median lifespan nearly doubled to 1136, 10.7\% of cells were still alive at $t = 3{,}000$, and no cell failed in the absence of stress events, because an empty buffer is not lethal when repair is independent of capacity. All cells still alive at $t = 3{,}000$ had an empty buffer. The dependence of repair on capacity is therefore necessary for the age dependence. Damage-dependent erosion makes no measurable difference in the reference model, because at nearly constant resting damage it is equivalent to intrinsic loss.

\begin{table}[htbp]
\centering\small
\caption{Contribution of the two links between capacity and the damage side. Same initial resting rate of capacity loss ($E = B_0/1200$), stress as in Fig.~\ref{fig:survival} ($r = 0.02$, $\abar = 25$; 1,500 cells). Erosion $\lambda D$: damage-dependent capacity erosion; repair $f(b)$: capacity-dependent repair. Censored: alive at $t = 3{,}000$. GM $\beta$: Gompertz--Makeham rate. Event-free failure: failure time without stress events, followed to $t = 3{,}000$. The first row is the reference model (parameters of Table~\ref{tab:params}); each other row changes only the links stated.}
\label{tab:components}
\begin{tabular}{@{}llccll@{}}
\toprule
Erosion $\lambda D$ & Repair $f(b)$ & Median (IQR) & Censored & GM $\beta$ & Event-free failure \\
\midrule
yes ($\varphi = 0$) & yes & 583 (425--686) & 0\% & 0.0084 & 840 \\
no ($\varphi = 1$) & yes & 597 (435--706) & 0\% & 0.0082 & 859 \\
yes ($\varphi = 0$) & no ($f \equiv 1$) & 1136 (662--1949) & 10.7\% & 0.0003 & none \\
no ($\varphi = 1$) & no ($f \equiv 1$) & 1139 (668--1954) & 10.7\% & 0.0003 & none \\
\bottomrule
\end{tabular}
\end{table}

\subsection{The Strehler--Mildvan correlation}

Both parameters of the Gompertz term depend on the mean stress amplitude $\abar$: in the approximation, the initial Gompertz hazard is $h_0 = r\,e^{-A(1-\bo)/\abar}$ and the Gompertz rate is $\beta = A/(T_b\,\abar)$. Eliminating $\abar$ gives
\begin{equation}
\ln h_0 = \ln r - (1 - \bo)\,T_b\,\beta,
\label{eq:sm}
\end{equation}
so populations that differ only in how strongly they are stressed should lie on a line of slope $-(1-\bo)T_b = -802$ when $\ln h_0$ is plotted against $\beta$. Empirically, the Strehler--Mildvan correlation is found by comparing populations from different environments\cite{strehler1960,li2015}; in our model, these correspond to different values of $\abar$. Across five stress environments ($\abar = 15$, 20, 25, 30 and 40), the full stochastic simulations, including the feedback of events on capacity, followed this relation with a fitted slope of $-790$ for the Gompertz--Makeham parameters (Fig.~\ref{fig:survival}e; Supplementary Table~\ref{tab:S6}). The line lies slightly above the prediction (intercept $-3.80$ instead of $\ln r = -3.91$), consistent with the underestimated hazard level of the approximation. Pure Gompertz fits, as used in most empirical tests of the correlation, give a slope of $-759$. Harsher environments raise initial mortality and lower the Gompertz rate, reproducing the Strehler--Mildvan correlation. In our model, its slope is set by the overload threshold $\bo$ and the time scale $T_b$ of capacity loss.

\subsection{Repair impairment separates intrinsic from damage-driven capacity loss in the late-life tail}

Capacity can be lost intrinsically, at a rate independent of the cell's state, or through accumulated damage. We compared intrinsic ($\varphi = 1$) and damage-driven ($\varphi = 0$) capacity loss at the same initial rate of capacity decline, and asked whether weakening repair affects the two differently. With unimpaired repair ($R_{\max} = 120$, as in the reference model), both produce nearly identical outcomes (median lifespan 583 and 597; Supplementary Fig.~\ref{fig:S10}a), with a temporal-scaling distance of 0.02 (Supplementary Fig.~\ref{fig:S10}b). They respond differently when repair is impaired with the erosion coefficient $\lambda$ held fixed. With $R_{\max}$ reduced to 60\%, resting damage rises from 46.0 to 51.8. This accelerates damage-driven capacity loss and advances event-free failure from 840 to 750, whereas intrinsic loss is unaffected (859 to 858; Supplementary Table~\ref{tab:S5}).

Under stochastic stress, repair impairment roughly halves median lifespan in both cases (325 and 326), because acute damage escalation becomes more likely (23\% and 18\% of failures by buffer collapse, against 73\% with full repair). The two forms of capacity loss nevertheless differ in the late-life tail (Supplementary Fig.~\ref{fig:S10}a; Supplementary Table~\ref{tab:S4a}): the 95th-percentile lifespan was 695 (95\% bootstrap CI 684 to 705) with damage-driven and 785 (775 to 802) with intrinsic capacity loss, and 4.4\% versus 12.9\% of cells survived beyond $t = 700$. With full repair, the 95th percentiles differ much less (798 and 819). Repair impairment also changes the shape of the survival curve after rescaling by median lifespan (Kolmogorov--Smirnov distance 0.36; Supplementary Fig.~\ref{fig:S10}b), as do changes in mean stress amplitude (0.28 and 0.26 for $\abar = 15$ and 40). Our model therefore predicts that these interventions break temporal scaling\cite{stroustrup2016}.

\section{Discussion}

Our model shows that a cell can maintain nearly constant resting damage while gradually losing its ability to withstand additional stress. In young cells, tolerance is set mainly by the damage--repair system and changes little. As buffering capacity declines, the remaining margin before buffer overload becomes the factor that determines tolerance. This margin decreases linearly with capacity and reaches zero at the threshold $\bo$, beyond which buffer collapse is irreversible. A sudden stress event and gradual capacity loss can therefore lead to the same outcome: exhaustion of the remaining buffer reserve and subsequent failure.

Vitality models describe how declining resistance to stress produces mortality that increases with age. The link from linearly declining tolerance and exponentially distributed challenges to the Gompertz law is Strehler and Mildvan's\cite{strehler1960}, developed further in vitality and barrier-crossing models\cite{sacher1962,anderson2000,weitz2001,li2013,li2015}. We do not claim it as new. What our model adds is a cellular mechanism for each ingredient those models assume. Linear vitality loss arises from the margin $\theta B - cS_0$ under a constant rate of capacity loss. The age-independent extrinsic term arises from a damage-escalation threshold that is insensitive to capacity. The switch between them occurs at a computable capacity ($b = 0.753$). The age-independent term requires that stress events are faster than the induction of the buffer; with a fast buffer, events overload it, tolerance declines from the start, and the hazard is Gompertz without a Makeham term (Supplementary Note~\ref{note:tau}). The rate and the order of magnitude of both hazard terms, and the slope of the Strehler--Mildvan relation, follow from cell-level parameters without fitting; the hazard level is underestimated by 16 to 48\% because the approximation ignores combined effects of successive events. In the overload-first regime, the two terms also correspond to two causes of failure in the simulations: acute damage escalation dominates young cells at a nearly constant rate, and stress-induced buffer collapse dominates old cells at an exponentially rising rate. The component analysis (Table~\ref{tab:components}) also shows which link matters: the age dependence requires that repair depend on protective capacity. Damage-dependent erosion of capacity, at nearly constant resting damage, is equivalent to intrinsic loss and matters only when resting damage is perturbed.

Our model is also complementary to data-driven dynamical descriptions of aging. Khodaee et al.\ used single-cell transcriptomic embeddings to quantify age-associated dissipation across tissues and cell types\cite{khodaee2025}. That approach characterises observed molecular trajectories without specifying a mechanism, whereas the present model specifies an explicit stress--protection--repair mechanism and asks how large a perturbation a cell can survive. The two are not directly compared here; a natural link would be to ask whether the cell states that such maps identify as fast-aging also show reduced tolerance to standardised challenges.

The single-cell hazard is not organismal mortality, and the Gompertz--Makeham form here describes failure of cells exposed to independent challenges. Translating it to organisms requires assumptions about how many cells must fail, about replacement and about shared challenges, which our model does not address.

Our results support the interpretation of aging as a loss of resilience\cite{ukraintseva2021,scheffer2018} while separating two of its measures: how fast a cell returns from a small perturbation, and how large a perturbation it can survive. In the overload-first regime ($\bo > \bfail$), which includes the reference model, the second declines from about 100 to zero while the first changes by less than 10\%, because the transition occurs in capacity, which has no equilibrium, rather than in the damage--repair variables in which recovery is measured. When repair fails before the buffer is overloaded, conventional slowing is visible, but only once most of the tolerance has been lost. Increases in recovery time with age at the organismal level\cite{pyrkov2021,avchaciov2022} may therefore reflect systems in the second regime, or integration over many cells and regulatory loops, and do not imply that recovery-time assays will detect vulnerability in every cell type. Challenge-based measures of reserve\cite{varadhan2008}, which probe the margin directly, are the natural readout in the first regime.

Protective capacity cannot regenerate in our model, so failure is inevitable and the point of no return at $\bo$ is defined relative to this assumption: crossing the threshold leads to failure because the cell cannot restore its buffering capacity. Within that limit, the consequences of a stress event depend on its intensity, duration and timing, and on the cell's history. Failure can nevertheless be delayed. Interventions that reduce stress exposure or enhance repair improve survival without restoring lost capacity, whereas interventions that preserve the overload margin act on the quantity that sets tolerance.

The variables are effective quantities. The inducible buffer could represent stress-response pathways such as the heat-shock response\cite{richter2010}, and its capacity could reflect the functional reserve of proteostasis and redox networks\cite{labbadia2015}; the early collapse of heat-shock inducibility in \emph{C.~elegans} is consistent with a buffer that is lost well before function\cite{benzvi2009}. The repair component could represent DNA-damage responses or other repair processes whose efficiency depends on shared cellular resources. PARP-dependent DNA repair is one example of biphasic behaviour, with moderate damage stimulating PARP activation and severe damage driving NAD\textsuperscript{+} depletion\cite{verdin2015,schumacher2021,fang2016}; shared NAD\textsuperscript{+} metabolism could also underlie the dependence of repair on protective capacity\cite{verdin2015}. Our model produces a Makeham term only when the buffer is induced slowly compared with the duration of stress events ($\tau \gg \sigma$), which would correspond to acute challenges that are over before an inducible protective response such as the heat-shock response is fully active. These mappings are hypotheses: the biphasic repair function and $f(b)$ are phenomenological, and the present results do not show that any specific pathway follows them.

Testing these mechanisms requires experiments. Single-cell systems with sharp, age-dependent transitions, such as the abrupt entry of aging yeast mother cells into senescence\cite{fehrmann2013,li2020}, offer a direct test. Irreversible capacity loss may also be most relevant to long-lived post-mitotic cells such as neurons, although even there protective components are renewed, so irreversibility is an approximation on the modelled time scale.

Our model makes six testable predictions. First, survival of a standardised stress challenge should decline with age much more than resting damage markers change. Over the age range in which the buffer margin sets tolerance, the critical challenge should fall approximately linearly with age.

Second, the order of buffer overload and repair failure determines whether recovery time warns of failure. Where overload comes first, recovery from small perturbations should be unchanged until shortly before failure, and challenge-based reserve should be the earlier readout.

Third, brief intense stress and prolonged mild stress of equal total exposure should have different outcomes, with the former causing acute failure and the latter capacity depletion.

Fourth, impairing repair should shorten the late-life tail of survival when capacity loss is damage-driven but not when it is intrinsic, and should change the shape of the rescaled survival curve. Where an intervention that impairs repair leaves survival curves temporally scaled\cite{stroustrup2016}, the reference regime of this model does not describe that system.

Fifth, across environments that differ in stress intensity, initial mortality and Gompertz rate should be negatively related with a slope set by the overload threshold and the time scale of capacity loss.

Sixth, the age-independent component of mortality should depend on how fast protection is induced relative to the duration of stress. Where challenges are shorter than the induction of protective responses, early failures should be acute and occur at a nearly constant rate; where protection follows the challenge, the age-independent component should be small, and failures at all ages should follow exhaustion of protective capacity.

Our model has several limitations. Parameters are illustrative, time is in arbitrary units, and predictions are qualitative. Variables are lumped and do not capture pathway-specific regulation. The exact linear tolerance law requires a threshold-linear overload term; with smooth overload, tolerance still declines monotonically and the hazard remains Gompertz--Makeham-like, but the analytic correspondence becomes approximate. The absence of early warning depends on $\bo > \bfail$, which holds for weak capacity dependence of repair and high background stress (Fig.~\ref{fig:recovery}d); the regime map covers $S_0$ and $K$ only, and extending it to $\theta$, $\kappa$ and $\tau_R^{\uparrow}$ remains to be done. Whether the hazard has a Makeham term depends on a different condition, the speed of the buffer relative to stress events ($\tau$ and $\sigma$; Supplementary Note~\ref{note:tau}). All events in a cohort have the same width; distributions of event widths, which would mix events that outrun the buffer with events it can follow, remain to be explored. All cells in a cohort share the same parameters, so every cell that escapes lethal events fails chronically at the same age ($t = 840$); this produces a sharp upper limit of lifespan and a steep rise of the hazard at the oldest ages that real populations, with variation between individuals, do not show. Variation in parameters such as initial capacity or the rate of capacity loss would smooth this limit. Our model describes a single cell with externally prescribed stress, no endogenous stress feedback, no replacement and no tissue-level compensation. Background stress is constant over life; an intrinsic, age-dependent rise in damage generation, for example from declining mitochondrial function, is not included and would add a further source of acceleration. It assumes irreversible capacity loss and no intrinsic molecular noise, which differs from the stochastic processes implicated in epigenetic aging\cite{meyer2024,tong2024,morozova2026}. Adding capacity regeneration would turn the point of no return from an assumption-dependent threshold into a separatrix of the full system, and is the most important extension.

In this minimal model, aging cells lose stress tolerance rather than accumulate resting damage, and in older cells tolerance is exactly the remaining margin to buffer overload. This margin provides a cellular origin for the linear vitality loss of Strehler--Mildvan theory, yields a Gompertz--Makeham hazard whose terms are approximately predicted from cell-level parameters, and explains why recovery speed and stress tolerance need not change together.

% =====================================================================
\section{Methods}

\subsection{Model}

The model represents a single cell by four state variables: activated buffer $X$, remaining buffering capacity $B$, damage $D$ and repair activity $R$, driven by a prescribed stress signal $S(t)$ (Fig.~\ref{fig:model}). Variables are effective quantities rather than molecular species. $X$ is the protective response activated by stress and $B$ the maximum protection available, so capacity can decline without a change in activation. The complete system is
\begin{align}
\frac{dX}{dt} &= \frac{c\,S(t) - X}{\tau}, \label{eq:X}\\
\frac{dB}{dt} &= -\ell - \lambda D - \kappa\,\Omega(X - \theta B), \qquad B \ge 0, \label{eq:B}\\
\frac{dD}{dt} &= G - R, \qquad D \ge 0, \label{eq:D}\\
\frac{dR}{dt} &= \frac{R^*(D,b) - R}{\tau_R(R^*, R)}, \qquad
\tau_R(R^*, R) = \begin{cases} \tau_R^{\uparrow} & \text{if } R^* > R,\\ \tau_R^{\downarrow} & \text{if } R^* \le R, \end{cases} \label{eq:R}
\end{align}
with $b = B/B_0$ and the quantities defined below. The behaviour of the individual components is illustrated in Supplementary Note~\ref{note:components}.

\paragraph{Parameter values.} Time and stress are measured in arbitrary units, and no parameter is calibrated to a specific biological system. Analytic results (the overload threshold $\bo$, the structure of the resting states, the form $\acrit = A(b - \bo)$, the hazard approximation and the Strehler--Mildvan slope) hold for general parameter values. Numerical results use the illustrative parameter set in Table~\ref{tab:params}. We refer to this parameter set, with capacity-dependent repair, damage-driven capacity loss ($\varphi = 0$) and unimpaired repair ($R_{\max} = 120$), as the \emph{reference model}, and to its cohort under random stress events as the reference cohort. All other conditions differ from the reference model only in the parameters stated. It was chosen to satisfy four qualitative conditions: the cell starts at a stable resting state ($G_0 < \Rpeak$; here $10 < 113.6$); capacity changes much more slowly than damage, repair and buffer activation ($\tau_R, \tau \ll B_0/E$; here $2$ and $15$ versus $1200$); the buffer is overloaded at rest before repair loses stability ($\bo > \bfail$; here $0.3125 > 0.179$); and stress events are short compared with buffer induction, so that in a young cell damage escalation occurs at a smaller amplitude than buffer collapse ($a_D < A(1 - \bo)$; here $\tau = 15$, $\sigma = 3$ and $102 < 155$). The dependence of the results on the third condition is examined with a regime map over $S_0$ and $K$ (Fig.~\ref{fig:recovery}d) and with a population in the other regime (Supplementary Note~\ref{note:thresholds}), and the dependence on the fourth by varying $\tau$ (Supplementary Note~\ref{note:tau}).

\paragraph{Stress.} Stress is a constant background $S_0$ with Gaussian events,
\begin{equation}
S(t) = S_0 + \sum_j a_j \exp\!\left[-\frac{(t - t_j)^2}{2\sigma^2}\right].
\end{equation}
In stochastic simulations, events follow a Poisson process of rate $r$ on $[3\sigma, 3000]$ and amplitudes are independent draws from an exponential distribution with mean $\abar$ (or, where stated, a gamma distribution with shape 2 or a half-normal distribution with the same mean). Randomness enters the model only through the stress input; for a given stress history the trajectory is deterministic.

\paragraph{Buffer.} The activated buffer follows stress with induction time $\tau$ (Eq.~\ref{eq:X}) and settles at $X = cS$ under constant stress. $X$ is the protection the cell requests and is not bounded by capacity: it can exceed $B$, and then only $B$ is absorbed. The overload term $\Omega(X - \theta B)$ in Eq.~\ref{eq:B} is thus the demand above what the remaining capacity can safely supply. The absorbed stress rate is $O = \min(X, B)$ and damage generation is $G = \max(0, S - O)$. At rest ($S = S_0$, no stress events), the activated buffer settles at the resting buffer activation $X = cS_0$, and damage is generated at the resting damage generation
\begin{equation}
G_0(b) = S_0 - \min(cS_0,\; bB_0),
\end{equation}
which equals $(1-c)S_0$ as long as $b \ge cS_0/B_0$.

\paragraph{Capacity.} Capacity declines irreversibly (Eq.~\ref{eq:B}), where $\ell$ is intrinsic loss, $\lambda$ scales damage-dependent erosion and $\kappa$ scales overload loss. We use $\Omega(z) = \max(0, z)$ throughout. To test robustness, we replace it by the softplus $\Omega(z) = w\ln(1 + e^{z/w})$ of width $w$, which tends to $\max(0, z)$ as $w \to 0$. There is no replenishment term, and $B = 0$ is absorbing.

At rest $X = cS_0$, so overload at rest begins when $b$ falls below $\bo = cS_0/(\theta B_0)$. We parameterise $\ell$ and $\lambda$ through the initial resting loss rate $E = \ell + \lambda\bar D$ and the intrinsic fraction $\varphi = \ell/E$:
\begin{equation}
\ell = \varphi E, \qquad \lambda = \frac{(1-\varphi)E}{\bar D},
\end{equation}
where $\bar D = 46.0$ is the resting damage at full capacity for the parameters in Table~\ref{tab:params}. In the young resting cell, every value of $\varphi$ loses capacity at the same rate $E$; the cases differ only when damage deviates from $\bar D$. Unless stated otherwise, $\varphi = 0$, so all age-related loss at rest is damage-driven; $\varphi = 1$ corresponds to purely intrinsic loss. When repair is altered ($R_{\max}$ varied), $\lambda$ is held at its value for the unaltered $R_{\max}$, so resting damage changes and damage-dependent erosion changes with it.

\paragraph{Damage and repair.} Target repair is
\begin{equation}
R^*(D,b) = R_{\max}\, f(b)\, \alpha(D)\, V(D),
\end{equation}
with activation $\alpha(D) = 1/\bigl(1 + e^{-\ka(D - \Da)}\bigr)$, failure $V(D) = 1/\bigl(1 + e^{\kf(D - \Df)}\bigr)$ and capacity dependence
\begin{equation}
f(b) = \frac{(1 + K^n)\, b^n}{b^n + K^n}, \qquad f(1) = 1,\quad f(0) = 0.
\end{equation}
$f$ is a Hill function rescaled so that repair at full capacity is unaffected; $K$ is the relative capacity at which repair is reduced to about half, and $n$ sets the steepness. $f(b)$ scales the height of the repair curve without moving it along the $D$ axis, so $\Rpeak(b) = f(b)\,\Rpeak(1)$. $R_{\max}$ scales the curve but is not its maximum: with the values in Table~\ref{tab:params}, $\Rpeak(1) = 113.6$. Damage and repair evolve according to Eqs.~\ref{eq:D} and~\ref{eq:R}. Repair follows its target with a delay, but the delay differs between the two directions: repair is induced slowly ($\tau_R^{\uparrow}$) when damage rises and switched off quickly ($\tau_R^{\downarrow} \ll \tau_R^{\uparrow}$) when damage falls. The slow induction is what allows a fast stress event to outrun repair (acute damage escalation). With a single time constant for both directions, the damage--repair loop overshoots: repair is still elevated when damage has returned to rest, and damage falls below its resting level before settling. The fast switch-off removes this overshoot without changing the response to rising damage; with $\tau_R^{\downarrow} = 0.05$ instead of $0.2$, the critical amplitude at full capacity changed by 0.04. The vector field remains continuous, because both branches vanish at $R = R^*$. To test the role of capacity-dependent repair, we also simulate the model with $f(b)$ replaced by 1, so that repair does not depend on capacity (denoted $f \equiv 1$).

\paragraph{Frozen-capacity equilibria.} As long as $D > 0$, capacity keeps declining, so the full system has no equilibrium. Capacity, however, changes much more slowly than $X$, $D$ and $R$: the ratio of the repair response time to the time scale of capacity loss is $\tau_R E/B_0 = 1/600$. We therefore treat $b$ as a fixed parameter and analyse the equilibria of the remaining system at background stress. There $X = cS_0$ and $G = G_0(b)$, so equilibria satisfy $R = G_0(b)$ and $R^*(D, b) = G_0(b)$. Because $R^*$ is unimodal in $D$, this equation has two roots for $G_0(b) < \max_D R^*(D,b)$, a stable resting state on the rising flank and a saddle on the falling flank; both were computed numerically by root finding on either side of the maximum. Existence and uniqueness of the repair saddle-node $\bfail$ and the criterion for $\bo > \bfail$ are derived in Supplementary Note~\ref{note:thresholds}. The repair saddle-node $\bfail$ is the capacity at which $\max_D R^*(D, b) = G_0(b)$.

\begin{table}[htbp]
\centering\small
\caption{Illustrative parameter set (arbitrary units of time and stress). Values are not calibrated; see Parameter values.}
\label{tab:params}
\begin{tabular}{@{}llc@{}}
\toprule
Parameter & Description & Value \\
\midrule
$S_0$ & Background stress & 20 \\
$c$ & Steady-state buffer activation per unit stress & 0.5 \\
$\tau$ & Buffer induction time & 15 \\
$B_0$ & Initial buffering capacity & 40 \\
$\theta$ & Overload threshold (fraction of capacity) & 0.8 \\
$\kappa$ & Overload loss coefficient & 0.2 \\
$E$ & Initial resting capacity-loss rate & $B_0/1200$ \\
$\varphi$ & Intrinsic fraction of capacity loss & 0 \\
$R_{\max}$ & Repair scale & 120 \\
$\Da$, $\ka$ & Repair activation midpoint, steepness & 70, 0.1 \\
$\Df$, $\kf$ & Repair failure midpoint, steepness & 110, 0.5 \\
$\tau_R^{\uparrow}$ & Repair induction time (rising damage) & 2 \\
$\tau_R^{\downarrow}$ & Repair switch-off time (falling damage) & 0.2 \\
$K$, $n$ & Capacity dependence of repair & 0.3, 4 \\
$r$ & Stress-event rate (stochastic) & 0.02 \\
$\abar$ & Mean event amplitude (stochastic) & 25 \\
$\sigma$ & Stress-event width & 3 \\
\bottomrule
\end{tabular}
\end{table}

\subsection{Numerical methods}

\paragraph{Integration.} Equations were integrated with an explicit Euler scheme ($\Delta t = 0.01$ for deterministic and $\Delta t = 0.02$ for stochastic simulations), with $B$ and $D$ constrained to be non-negative and pulse contributions evaluated within $\pm 6\sigma$ of their centres. All four equations are integrated together, because damage acts on capacity and capacity acts on repair. Failure was recorded when $D$ exceeded 300, far beyond the saddle; this is a numerical criterion for entry into runaway damage, not the boundary that causes it. Simulations started at the stable frozen-capacity equilibrium for the initial capacity ($X = cS_0$, $R = G_0(b)$, $D$ the lower root). Halving $\Delta t$ changed critical amplitudes by at most 0.02 (Supplementary Table~\ref{tab:S1}). For 300 cells with identical stress sequences, $\Delta t = 0.01$ and $0.02$ gave medians of 586.0 and 586.0, individual lifespans differed by at most 0.8, and no cell changed survival classification.

\paragraph{Critical amplitude and failure mode.} $\acrit$ was found by bisection (18 iterations between 0 and 400, resolution 0.002) for a single pulse ($\sigma = 3$) at $t = 30$ applied to a cell at rest at capacity $b$, followed to $t = 400$; the long window captures the slow collapse of capacity just below $\bo$ (Supplementary Note~\ref{note:thresholds}). During the test $\ell = \lambda = 0$, so that the perturbation, including its overload loss, is isolated from background decline. If the cell failed without a pulse, $\acrit = 0$. For each $b$, the trajectory at $1.01\,\acrit$ was classified as buffer collapse if capacity had fallen below $\bo$ before damage first crossed the saddle $D_u(b)$, and otherwise as damage escalation. The boundary between the two regimes was located by bisection in $b$. Adding the extra damage-dependent erosion $\lambda(D - D_s(b))$ caused by elevated damage during the pulse changed $\acrit$ by less than 0.1\% in the escalation regime and by at most 2.2\% for $b \ge 0.4$.

\paragraph{Exact form of tolerance in the buffer-collapse regime.} With $\ell = \lambda = 0$, write $x = X - cS_0$ and $y = \theta B - cS_0 = \theta B_0(b - \bo) \ge 0$ for a cell at rest. During a pulse $s(t) = a\,g(t)$,
\begin{equation}
\frac{dx}{dt} = \frac{c\,a\,g(t) - x}{\tau}, \qquad \frac{dy}{dt} = -\theta\kappa\,\max(0,\; x - y).
\end{equation}
$D$ and $R$ do not enter these equations. The solution is positively homogeneous of degree one in $(a, y(0))$: scaling both by $k > 0$ scales $x(t)$ and $y(t)$ by $k$. $y$ never increases. If $y$ ends below zero, then after the pulse $x \to 0 > y$, overload continues, $y$ decreases exponentially and $B$ reaches zero in finite time. Because $\bo > \bfail$, repair then fails. If $y$ stays non-negative, overload stops and the cell returns to rest with reduced capacity. In this regime the failure condition is therefore $\min_t y(t) < 0$, and homogeneity gives $\acrit = A(b - \bo)$, with $A$ depending only on $c$, $\tau$, $\theta\kappa$, $B_0$ and the pulse shape. The relation holds while the pulse does not first cause damage escalation, which defines the regime boundary $b = 0.753$.

\paragraph{Recovery.} Capacity was frozen ($\ell = \lambda = \kappa = 0$) and resting cells were perturbed in two ways. For a damage perturbation, damage was raised by 2 above its resting value with repair at rest and constant damage generation; the recovery time is the time after which the deviation of damage stays below 5\% of the perturbation. For a stress pulse, a pulse of $a = 2$, $\sigma = 3$ was applied at rest; the first-return time is the interval from maximal deviation of $D$ to its first return within 5\% of that deviation. The relaxation time $1/|\mu|$ is the inverse of the slow eigenvalue of the Jacobian on the switch-off side of the repair dynamics (Supplementary Note~\ref{note:recovery}).

\paragraph{Speed of the buffer response.} The critical amplitude, failure mode and regime boundary were computed as above for $\tau = 1$, 3, 5, 8, 10, 15, 20, 30 and 50 at $\sigma = 3$, and the escalation threshold additionally without overload loss ($\kappa = 0$). For each $\tau$, a cohort of 1,500 cells with the stress histories of the reference cohort was simulated and fitted as described below. To test whether the ratio $\tau/\sigma$ alone determines the result, $\tau$ and $\sigma$ were varied together at $\tau/\sigma = 5$. Halving $\Delta t$ changed $\acrit$ by at most 0.02 at $\tau = 3$ and 30.

\paragraph{Regime map.} $\bo$ and $\bfail$ were computed on a grid of $S_0$ (8 to 36, 29 values) and $K$ (0.1 to 0.7, 31 values) with other parameters as in Table~\ref{tab:params}.

\paragraph{Stochastic lifespans and hazard models.} Each condition comprised 1,500 cells followed to $t = 3000$, with survivors right-censored. Each cell received its own random stress history from a fixed random seed, so that cohorts differing only in parameters saw identical event times and amplitudes (common random numbers); across five seeds the median lifespan of the reference cohort varied between 574 and 583. Events are placed only at $t \ge 3\sigma$ so that every pulse rises smoothly from background stress; a pulse centred closer to $t = 0$ would already be partly risen at the start of the simulation and act as an abrupt step, which lowers the critical amplitude to about 59. Gompertz ($h = h_0\,e^{\beta t}$), Gompertz--Makeham ($h = h_M + h_0\,e^{\beta t}$), Weibull and logistic (Perks; gamma-Gompertz, $h = h_0\,e^{\beta t}/[1 + s\,(h_0/\beta)(e^{\beta t} - 1)]$) hazards were fitted to individual lifespans by maximum likelihood with censoring (Nelder--Mead optimisation of log-parameters from several starting points) and compared by AIC. Confidence intervals for the Gompertz doubling time and for the Gompertz--Makeham parameters of the reference cohort are percentile intervals from 300 and 1,000 bootstrap resamples of cells, respectively. We also report log-linear least-squares fits to hazards in 25-unit bins (bins with at least five failures and 20 cells at risk). Temporal scaling was assessed with the two-sample Kolmogorov--Smirnov distance between lifespan distributions rescaled by their medians.

\paragraph{Analytic hazard.} The predicted hazard was $h(t) = r\exp(-\acrit(t)/\abar)$, with $\acrit(t)$ evaluated along the event-free trajectory every 25 time units and interpolated; the predicted survival is $\exp(-\int_0^t h)$. To test the assumption that failure is caused by single events above the tolerance, we identified for every failed cell of the reference cohort the largest event in the 30 time units before failure and compared its amplitude with $\acrit$ at the capacity shortly before that event. $T_b = A/\gamma = 1167$ is the time scale over which capacity declines by one unit of $b$.

\subsection{Code availability}
Simulation and analysis code was written in Python~3 with NumPy and Matplotlib only (maximum-likelihood fits use a Nelder--Mead simplex implemented in the code). One script reproduces each Results step and a further script draws all figures. The code will be deposited on GitHub and archived on Zenodo under the following Link: \url{https://doi.org/10.5281/zenodo.24560983}

\subsection{Use of AI tools}
The authors used Claude (Anthropic), an AI assistant, during this work: to edit and restructure the manuscript text, to restructure and re-implement the simulation and analysis code, which was first written by J.S.G. All modelling and mathematical decisions were made by the authors, who also interpreted the results. J.S.G.\ ran all scripts independently and checked every number reported in the manuscript against the code output. The authors reviewed and edited all AI-assisted content and take full responsibility for the content of the publication.

% =====================================================================
\section*{Data availability}
No experimental data were generated. All simulation outputs can be regenerated with the code described under Code availability.

\section*{Acknowledgements}
Open access funding provided by Chalmers University of Technology. This study was supported by a starting grant from the Chalmers Area of Advance Health Engineering to A.P. and the Swedish Research Council (2023-04319) to M.C. This work was partially supported by the Research Council of Norway through its Centres of Excellence scheme, project number 332713. The data handling was enabled by resources provided by the National Academic Infrastructure for Supercomputing in Sweden (NAISS), partially funded by the Swedish Research Council through grant agreement no. 2022-06725.

\section*{Author contributions}
J.S.G.\ developed and refined the model, implemented the simulation code, performed the analysis and simulations, verified all reported results against the code, prepared the figures and wrote the manuscript. T.M.\ checked the mathematical formulation and analysis and revised the manuscript. N.P.M.\ and H.L.N.\ provided biological background and contributed to the biological interpretation. M.C.\ supervised the work, checked the mathematical formulation and analysis and revised the manuscript. A.P.\ conceived the project, supervised and administered it and revised the manuscript. All authors read and approved the final manuscript.

\section*{Competing interests}
The authors declare no competing interests.

% =====================================================================
\clearpage
\section*{Figures}

\begin{figure}[htbp]
\centering
\includegraphics[width=\linewidth]{fig1_model.pdf}
\caption{\textbf{Model structure.} Stress induces the activated buffer $X$ with time scale $\tau$; the absorbed stress rate $O = \min(X, B)$ is subtracted from stress to give damage generation $G$. Overload of the buffer ($X > \theta B$) and intrinsic loss reduce capacity $B$, which can only decline. Repair $R$ follows a biphasic target that is induced by damage and fails at high damage; it is induced slowly and switched off quickly. Blue arrows mark the two links between capacity and the damage side: damage erodes capacity ($\lambda D$) and capacity scales repair ($f(b)$, $b = B/B_0$). Together they close a positive loop $D \to B \to R \to D$. The second link is necessary and sufficient for age-dependent failure (Table~\ref{tab:components}).}
\label{fig:model}
\end{figure}

\begin{figure}[htbp]
\centering
\includegraphics[width=\linewidth]{fig2_resting_ageing.pdf}
\caption{\textbf{Resting states, the two capacity thresholds and ageing without stress events.} (a) Target repair $R^*(D)$ at full capacity and resting damage generation $G_0 = (1-c)S_0$, the damage generated by background stress alone. Filled circle, stable resting state; open circle, saddle, which lies beyond the repair-failure midpoint $\Df$ (dotted). (b) The two capacity thresholds as crossings of rates, with capacity treated as fixed. Overload threshold $\theta B$ (dashed) and resting buffer activation $cS_0$, the buffer activation under background stress alone; shaded, buffer reserve $\theta B - cS_0$, which vanishes at the overload threshold $\bo$ (red point). Maximal repair rate $f(b)\Rpeak$ and resting damage generation $G_0(b)$, which rises once the buffer can no longer absorb $cS_0$; they cross at the repair saddle-node $\bfail$ (black point). (c) Ageing without stress events: relative capacity $b$ (left axis) and damage $D$ (right axis); dashed line, $\bo$; dotted vertical line, failure.}
\label{fig:fixedpoints}
\end{figure}

\begin{figure}[htbp]
\centering
\includegraphics[width=\linewidth]{fig3_tolerance.pdf}
\caption{\textbf{Stress tolerance is the lower of two thresholds.} (a) Critical amplitude $\acrit$ of a single stress pulse ($\sigma = 3$) versus relative capacity $b$, with intrinsic and damage-dependent capacity loss suspended during the test. Points, simulation. Dashed lines, thresholds of the two failure routes: damage escalation (blue, about 102) and buffer collapse (pink, $A(b - \bo)$ with $A = 225.0$); $\acrit$ is the lower of the two. Grey, buffer-collapse regime ($\bo < b < 0.753$). Top axis, age at which a cell without stress events reaches capacity $b$. (b) Damage escalation at $b = 0.9$: damage (blue) and repair (green) after a pulse of $0.97\,\acrit$ (solid) and $1.03\,\acrit$ (dashed). Above $\acrit$, damage reaches the range in which repair fails, repair collapses and damage runs away. (c) Buffer collapse at $b = 0.6$: relative capacity (pink, left axis) and damage (blue, right axis); line styles as in b. The pulse overloads the buffer and removes capacity. Above $\acrit$, capacity falls below $\bo$ (dotted), the buffer empties, and damage runs away after it has already returned close to rest.}
\label{fig:tolerance}
\end{figure}


\begin{figure}[htbp]
\centering
\includegraphics[width=\linewidth]{fig4_routes.pdf}
\caption{\textbf{Event-driven routes to failure and stress history.} (a) Acute damage escalation in a young cell: a pulse of amplitude 110 at $t = 150$, above $\acrit = 101$ at this age. Damage (blue) crosses the saddle of the damage--repair system (dashed) during the pulse (grey, $t_0 \pm 2\sigma$), repair (green, dashed) fails, and damage runs away while capacity (pink, right axis) is still high. (b) Stress-induced buffer collapse in an older cell: a pulse of amplitude 85 at $t = 400$, above $\acrit = 80$. Damage stays below the saddle during the pulse, but capacity is pushed below $\bo$ (dotted; first vertical line); damage falls briefly below its resting level, the buffer empties (second vertical line), and damage then crosses the saddle and runs away. (c) Failure time after six pulses of equal area and different width, spaced 60 time units apart from $t = 100$. (d) Failure time after six pulses of amplitude 60 and width 3 with different spacing, from $t = 100$. Dotted line, failure without stress events (Fig.~\ref{fig:fixedpoints}c).}
\label{fig:routes}
\end{figure}

\begin{figure}[htbp]
\centering
\includegraphics[width=\linewidth]{fig5_recovery.pdf}
\caption{\textbf{Recovery time does not track the loss of stress tolerance.} Capacity is frozen at relative capacity $b$; recovery time is the time for damage to return within 5\% of rest after a damage perturbation (damage raised by 2). (a) Model ($K = 0.3$, buffer overload first, $\bo > \bfail$): recovery time (blue) and critical amplitude $\acrit$ (grey, right axis), down to just above $\bo$ (dashed). Recovery does not change while tolerance is lost. (b) As (a) for $K = 0.65$, where the repair saddle-node $\bfail$ (dotted) precedes buffer overload: recovery slows before failure. (c) Recovery time relative to full capacity against the remaining tolerance ($\acrit$ in \% of its value at $b = 1$) for both cases. Even when repair fails first, recovery becomes twice as slow (dotted line) only when about 13\% of the tolerance remains. (d) Regime map: $\bfail - \bo$ over background stress $S_0$ and capacity dependence of repair $K$, other parameters as in Table~\ref{tab:params}. Black line, $\bfail = \bo$ (Eq.~\ref{eq:regime}). Circle, model; square, $K = 0.65$.}
\label{fig:recovery}
\end{figure}

\begin{figure}[htbp]
\centering
\includegraphics[width=\linewidth]{fig6_survival.pdf}
\caption{\textbf{Gompertz--Makeham mortality arises from the loss of stress tolerance.} Cohorts of 1,500 cells under random stress events ($r = 0.02$, exponential amplitudes with mean $\abar = 25$). (a) Kaplan--Meier survival (black) and the survival implied by the maximum-likelihood Gompertz--Makeham fit (dashed); dotted lines, median lifespan. (b) Hazard of all failures (bins of 25 time units) and separately of failures by damage escalation (squares) and by buffer collapse (triangles; bins of 50, at least 50 cells at risk), with the Gompertz--Makeham fit and the prediction $r\,e^{-\acrit(t)/\abar}$, the rate of events that exceed the current tolerance. The prediction levels off at $h = r$ when every event is lethal. (c) Critical amplitude along the trajectory without stress events, the cause of the two phases in b. Grey, age below $t \approx 300$, where tolerance is set by damage escalation and is nearly constant, giving the constant Makeham term; afterwards tolerance falls linearly, and the hazard rises exponentially (Gompertz term). (d) Hazard of the model and of the same model with repair independent of capacity ($f \equiv 1$), bins of 50; without capacity-dependent repair, the hazard does not rise with age. (e) Strehler--Mildvan relation across five stress environments ($\abar = 15$ to 40). Larger mean stress raises the initial Gompertz hazard $h_0$ and lowers the Gompertz rate $\beta$; since both depend on $\abar$ through the same tolerance line, the environments fall on the predicted line $\ln h_0 = \ln r - (1 - \bo)T_b\beta$ (dashed). Points, Gompertz--Makeham fits to the simulated cohorts.}
\label{fig:survival}
\end{figure}

% =====================================================================
\clearpage
\begin{thebibliography}{45}
\bibitem{lopezotin2023} López-Otín C, Blasco MA, Partridge L, Serrano M, Kroemer G. Hallmarks of aging: an expanding universe. \emph{Cell} \textbf{186}, 243--278 (2023).
\bibitem{kirkwood2005} Kirkwood TBL. Understanding the odd science of aging. \emph{Cell} \textbf{120}, 437--447 (2005).
\bibitem{benzvi2009} Ben-Zvi A, Miller EA, Morimoto RI. Collapse of proteostasis represents an early molecular event in \emph{Caenorhabditis elegans} aging. \emph{Proc Natl Acad Sci USA} \textbf{106}, 14914--14919 (2009).
\bibitem{fehrmann2013} Fehrmann S et al. Aging yeast cells undergo a sharp entry into senescence unrelated to the loss of mitochondrial membrane potential. \emph{Cell Rep} \textbf{5}, 1589--1599 (2013).
\bibitem{li2020} Li Y et al. A programmable fate decision landscape underlies single-cell aging in yeast. \emph{Science} \textbf{369}, 325--329 (2020).
\bibitem{horvath2013} Horvath S. DNA methylation age of human tissues and cell types. \emph{Genome Biol} \textbf{14}, R115 (2013).
\bibitem{levine2018} Levine ME et al. An epigenetic biomarker of aging for lifespan and healthspan. \emph{Aging} \textbf{10}, 573--591 (2018).
\bibitem{lu2022} Lu AT et al. DNA methylation GrimAge version 2. \emph{Aging} \textbf{14}, 9484--9549 (2022).
\bibitem{belsky2022} Belsky DW et al. DunedinPACE, a DNA methylation biomarker of the pace of aging. \emph{eLife} \textbf{11}, e73420 (2022).
\bibitem{oh2023} Oh HSH et al. Organ aging signatures in the plasma proteome track health and disease. \emph{Nature} \textbf{624}, 164--172 (2023).
\bibitem{meyer2024} Meyer DH, Schumacher B. Aging clocks based on accumulating stochastic variation. \emph{Nat Aging} \textbf{4}, 871--885 (2024).
\bibitem{tong2024} Tong H et al. Quantifying the stochastic component of epigenetic aging. \emph{Nat Aging} \textbf{4}, 886--901 (2024).
\bibitem{ukraintseva2021} Ukraintseva S et al. Decline in biological resilience as key manifestation of aging: potential mechanisms and role in health and longevity. \emph{Mech Ageing Dev} \textbf{194}, 111418 (2021).
\bibitem{scheffer2018} Scheffer M et al. Quantifying resilience of humans and other animals. \emph{Proc Natl Acad Sci USA} \textbf{115}, 11883--11890 (2018).
\bibitem{pyrkov2021} Pyrkov TV et al. Longitudinal analysis of blood markers reveals progressive loss of resilience and predicts human lifespan limit. \emph{Nat Commun} \textbf{12}, 2765 (2021).
\bibitem{scheffer2009} Scheffer M et al. Early-warning signals for critical transitions. \emph{Nature} \textbf{461}, 53--59 (2009).
\bibitem{kuehn2011} Kuehn C. A mathematical framework for critical transitions: bifurcations, fast--slow systems and stochastic dynamics. \emph{Physica D} \textbf{240}, 1020--1035 (2011).
\bibitem{ashwin2012} Ashwin P, Wieczorek S, Vitolo R, Cox P. Tipping points in open systems: bifurcation, noise-induced and rate-dependent examples in the climate system. \emph{Phil Trans R Soc A} \textbf{370}, 1166--1184 (2012).
\bibitem{ditlevsen2010} Ditlevsen PD, Johnsen SJ. Tipping points: early warning and wishful thinking. \emph{Geophys Res Lett} \textbf{37}, L19703 (2010).
\bibitem{boettiger2012} Boettiger C, Hastings A. Quantifying limits to detection of early warning for critical transitions. \emph{J R Soc Interface} \textbf{9}, 2527--2539 (2012).
\bibitem{gompertz1825} Gompertz B. On the nature of the function expressive of the law of human mortality. \emph{Phil Trans R Soc Lond} \textbf{115}, 513--583 (1825).
\bibitem{strehler1960} Strehler BL, Mildvan AS. General theory of mortality and aging. \emph{Science} \textbf{132}, 14--21 (1960).
\bibitem{sacher1962} Sacher GA, Trucco E. The stochastic theory of mortality. \emph{Ann N Y Acad Sci} \textbf{96}, 985--1007 (1962).
\bibitem{anderson2000} Anderson JJ. A vitality-based model relating stressors and environmental properties to organism survival. \emph{Ecol Monogr} \textbf{70}, 445--470 (2000).
\bibitem{weitz2001} Weitz JS, Fraser HB. Explaining mortality rate plateaus. \emph{Proc Natl Acad Sci USA} \textbf{98}, 15383--15386 (2001).
\bibitem{li2013} Li T, Anderson JJ. Shaping human mortality patterns through intrinsic and extrinsic vitality processes. \emph{Demogr Res} \textbf{28}, 341--372 (2013).
\bibitem{li2015} Li T, Anderson JJ. The Strehler--Mildvan correlation from the perspective of a two-process vitality model. \emph{Popul Stud} \textbf{69}, 91--104 (2015).
\bibitem{gavrilov2001} Gavrilov LA, Gavrilova NS. The reliability theory of aging and longevity. \emph{J Theor Biol} \textbf{213}, 527--545 (2001).
\bibitem{farrell2016} Farrell SG, Mitnitski AB, Rockwood K, Rutenberg AD. Network model of human aging: frailty limits and information measures. \emph{Phys Rev E} \textbf{94}, 052409 (2016).
\bibitem{karin2019} Karin O, Agrawal A, Porat Z, Krizhanovsky V, Alon U. Senescent cell turnover slows with age providing an explanation for the Gompertz law. \emph{Nat Commun} \textbf{10}, 5495 (2019).
\bibitem{kogan2015} Kogan V, Molodtsov I, Menshikov LI, Shmookler Reis RJ, Fedichev P. Stability analysis of a model gene network links aging, stress resistance, and negligible senescence. \emph{Sci Rep} \textbf{5}, 13589 (2015).
\bibitem{richter2010} Richter K, Haslbeck M, Buchner J. The heat shock response: life on the verge of death. \emph{Mol Cell} \textbf{40}, 253--266 (2010).
\bibitem{calabrese2017} Calabrese EJ, Mattson MP. How does hormesis impact biology, toxicology, and medicine? \emph{npj Aging Mech Dis} \textbf{3}, 13 (2017).
\bibitem{labbadia2015} Labbadia J, Morimoto RI. The biology of proteostasis in aging and disease. \emph{Annu Rev Biochem} \textbf{84}, 435--464 (2015).
\bibitem{verdin2015} Verdin E. NAD\textsuperscript{+} in aging, metabolism, and neurodegeneration. \emph{Science} \textbf{350}, 1208--1213 (2015).
\bibitem{kowald1996} Kowald A, Kirkwood TBL. A network theory of ageing: the interactions of defective mitochondria, aberrant proteins, free radicals and scavengers in the ageing process. \emph{Mutat Res} \textbf{316}, 209--236 (1996).
\bibitem{makeham1860} Makeham WM. On the law of mortality and the construction of annuity tables. \emph{J Inst Actuaries} \textbf{8}, 301--310 (1860).
\bibitem{stroustrup2016} Stroustrup N et al. The temporal scaling of \emph{ Caenorhabditis elegans} ageing. \emph{Nature} \textbf{530}, 103--107 (2016).
\bibitem{khodaee2025} Khodaee F et al. The dissipation theory of aging: a quantitative analysis using a cellular aging map. \emph{npj Aging} \textbf{11}, 86 (2025).
\bibitem{avchaciov2022} Avchaciov K et al. Unsupervised learning of aging principles from longitudinal data. \emph{Nat Commun} \textbf{13}, 6529 (2022).
\bibitem{varadhan2008} Varadhan R, Seplaki CL, Xue QL, Bandeen-Roche K, Fried LP. Stimulus-response paradigm for characterizing the loss of resilience in homeostatic regulation associated with frailty. \emph{Mech Ageing Dev} \textbf{129}, 666--670 (2008).
\bibitem{schumacher2021} Schumacher B, Pothof J, Vijg J, Hoeijmakers JHJ. The central role of DNA damage in the ageing process. \emph{Nature} \textbf{592}, 695--703 (2021).
\bibitem{fang2016} Fang EF et al. NAD\textsuperscript{+} replenishment improves lifespan and healthspan in ataxia telangiectasia models via mitophagy and DNA repair. \emph{Cell Metab} \textbf{24}, 566--581 (2016).
\bibitem{morozova2026} Morozova T, Axelson-Fisk M, Polster A. Regulatory bias constrains epigenetic aging trajectories. Preprint at \emph{bioRxiv} \url{https://doi.org/10.64898/2026.07.22.740004} (2026).
\end{thebibliography}

% =====================================================================
\clearpage
\appendix
\renewcommand{\thefigure}{S\arabic{figure}}
\renewcommand{\thetable}{S\arabic{table}}
\setcounter{figure}{0}
\setcounter{table}{0}
\section*{Supplementary Information}
\addcontentsline{toc}{section}{Supplementary Information}

\supnote{behaviour of the model components}\label{note:components}

This note illustrates each component of the model in isolation, before the components are combined. Figures~\ref{fig:S1} to~\ref{fig:S6} show the stress signal, the buffer and the repair target separately; repair is shown at full capacity, where $f(1) = 1$. Figure~\ref{fig:S7} shows why repair must depend on capacity and how the critical amplitude changes without this dependence and with a smooth overload term. Parameters are those of Table~\ref{tab:params} unless stated otherwise.

\paragraph{Stress.} Stress is a prescribed rate: a constant baseline $S_0$ plus Gaussian events of amplitude $a_j$, centre $t_j$ and width $\sigma$. The Gaussian form is a placeholder for unknown real stress time courses. The pulse area $a_j\sigma\sqrt{2\pi}$ is the total amount of stress delivered by an event. For the same area, a narrow pulse activates the buffer more strongly at first, but most of its stress has passed before the buffer has caught up (Fig.~\ref{fig:S1}).

\paragraph{Buffer activation.} $dX/dt = (cS - X)/\tau$ with $X(0) = cS_0$. The parameter $c$ sets the steady-state activation ($X = cS$ at constant stress) and $\tau$ sets how fast $X$ follows stress, for both rise and decay. For a pulse much shorter than $\tau$, $X$ has not caught up by the time the pulse ends, so most of a fast event reaches the damage side (Fig.~\ref{fig:S2}).

\paragraph{Buffer capacity.} To isolate the buffer, Figs.~\ref{fig:S3} and~\ref{fig:S4} use intrinsic loss only ($\varphi = 1$, so $dB/dt = -E - \kappa\max(0, X - \theta B)$ with $E = B_0/T_E$; $B = 0$ is absorbing). Damage then does not act on the buffer, and the buffer equations can be solved alone. Without overload, capacity falls linearly and reaches zero at $T_E$. Overload adds loss whenever activation exceeds the fraction $\theta$ of current capacity; total loss is the integral of the excess, so both the height and the duration of an overload count. In Fig.~\ref{fig:S3} (with $B_0 = 30$, so that the test pulse overloads the buffer), the pulse drives utilization $X/B$ to 1.10 and capacity falls from 29.0 to 10.3. Because the threshold $\theta B$ falls with $B$, a tipping point arises without being imposed: if the decay of $X$ wins, $B$ stabilises at a lower level; if the falling threshold wins, $B$ collapses, as for $B_0 = 20$, $\theta = 0.5$, $\kappa = 0.4$ or fast intrinsic loss ($T_E = 300$). With $S_0 > 0$, utilization at rest $cS_0/B$ rises as $B$ declines, so the same event costs more capacity late in life than early, and overload starts at rest once $B < cS_0/\theta$. In Fig.~\ref{fig:S4}, events of amplitude 50 to 70 early in life cost no capacity beyond the intrinsic loss, an event of amplitude 40 at $t = 600$ costs about 2.4 units, and a small event of amplitude 20 at $t = 700$ pushes capacity below $cS_0/\theta = 12.5$ ($t = 704$), after which the buffer empties ($t = 712$). With damage-driven loss ($\varphi < 1$) the same mechanisms apply, but the slow decline follows resting damage.

\paragraph{Damage generation.} The absorbed stress rate is $O = \min(X, B)$ and damage generation is $G = \max(0, S - O)$. At rest $G_0 = (1-c)S_0 > 0$, so repair is permanently active. After an event $X$ decays more slowly than $S$, so $G$ temporarily falls below $G_0$, and to zero for large events (Fig.~\ref{fig:S6}a). Once $B < cS_0$, resting generation rises to $S_0 - B$.

\paragraph{Repair.} At full capacity the target is $R^* = R_{\max}\alpha(D)V(D)$, the product of a logistic activation (midpoint $\Da$, steepness $\ka$) and a logistic failure (midpoint $\Df$, steepness $\kf$). $R_{\max}$ scales the curve but is not its maximum: with $R_{\max} = 120$ the peak is 113.6 (Fig.~\ref{fig:S5}). Actual repair follows the target with an induction time $\tau_R^{\uparrow}$ when damage rises and is switched off quickly ($\tau_R^{\downarrow} = 0.2$) when damage falls. Slow induction ($\tau_R^{\uparrow} = 5$) cannot keep up with a fast event: repair reaches only 51 while the target reaches 113.6, and damage runs away although the target would have been sufficient (Fig.~\ref{fig:S6}).

\paragraph{Why repair must depend on capacity.} If repair did not depend on capacity, buffer collapse alone would never be lethal: with an empty buffer, damage generation rises only to $S_0 = 20$, still well below the repair peak of 113.6, and damage settles at a new resting level (Fig.~\ref{fig:S7}). Buffer collapse and repair failure would then be unrelated events. The factor $f(b)$ in the repair target links them, so that loss of protective capacity also weakens repair, and the cell fails shortly after the buffer has collapsed (Methods; Supplementary Note~\ref{note:thresholds}).

\begin{figure}[htbp]
\centering\includegraphics[width=0.9\linewidth]{figS1_stress.pdf}
\caption{\textbf{Stress signal.} Single event at $t = 50$; default $S_0 = 20$, $a = 100$, $\sigma = 3$ (black). (a--c) Variation of $S_0$, $a$ and $\sigma$. (d) Response of the activated buffer $X$ ($c = 0.5$, $\tau = 15$) to pulses of equal area ($a\sigma = 300$).}
\label{fig:S1}
\end{figure}

\begin{figure}[htbp]
\centering\includegraphics[width=0.9\linewidth]{figS2_activation.pdf}
\caption{\textbf{Buffer activation.} (a) One Gaussian pulse ($a = 160$, $\sigma = 3$, $S_0 = 0$). Response of $X$ under variation of (b) $c$, (c) $\tau$ at fixed $c$ and (d) $\tau$ at fixed $k = c/\tau$. Default $c = 0.5$, $\tau = 15$ (black).}
\label{fig:S2}
\end{figure}

\begin{figure}[htbp]
\centering\includegraphics[width=\linewidth]{figS3_capacity.pdf}
\caption{\textbf{Buffer capacity.} Same pulse as Supplementary Fig.~\ref{fig:S2}; intrinsic loss only, $B_0 = 30$, $T_E = 1200$, $\theta = 0.8$, $\kappa = 0.2$. (a) Activated buffer, overload threshold and capacity. (b--e) Capacity under variation of $T_E$, $B_0$, $\theta$ and $\kappa$ (black, values of panel a). $T_E = 300$, $B_0 = 20$, $\theta = 0.5$ and $\kappa = 0.4$ lead to collapse.}
\label{fig:S3}
\end{figure}

\begin{figure}[htbp]
\centering\includegraphics[width=\linewidth]{figS4_buffer_lifetime.pdf}
\caption{\textbf{Buffer over a lifetime.} $S_0 = 20$, $B_0 = 40$, intrinsic loss only, six stress events. (a) Stress. (b) Activated buffer, capacity, overload threshold and absorbed stress rate; shaded, overload ($X > \theta B$). Early events cost no capacity beyond the intrinsic loss; late events of smaller amplitude overload the reduced buffer, and the event at $t = 700$ pushes capacity below $cS_0/\theta$, after which the buffer empties.}
\label{fig:S4}
\end{figure}

\begin{figure}[htbp]
\centering\includegraphics[width=\linewidth]{figS5_repair_target.pdf}
\caption{\textbf{Biphasic repair target at full capacity.} (a) Construction of $R^*$ from activation and failure ($R_{\max} = 120$, peak 113.6). (b--f) Variation of $R_{\max}$, $\Da$, $\ka$, $\Df$ and $\kf$ (black, default values).}
\label{fig:S5}
\end{figure}

\begin{figure}[htbp]
\centering\includegraphics[width=0.9\linewidth]{figS6_repair_lag.pdf}
\caption{\textbf{Repair induction time.} One event ($a = 80$, $\sigma = 3$) at $t = 50$ in a cell at full capacity. (a) Stress and damage generation. (b) Damage for induction times $\tau_R^{\uparrow} = 1$, 2 and 5. (c, d) Repair and repair target for $\tau_R^{\uparrow} = 2$ and 5. For $\tau_R^{\uparrow} = 5$, repair reaches only 51 while the target reaches 113.6, and damage runs away.}
\label{fig:S6}
\end{figure}

\begin{figure}[htbp]
\centering\includegraphics[width=\linewidth]{figS7_events.pdf}
\caption{\textbf{Capacity-independent repair.} (a, b) Ageing without stress events, with and without capacity-dependent repair: (a) relative capacity and (b) damage. In the model, damage runs away shortly after the buffer has collapsed ($t = 840$). With repair independent of capacity ($f \equiv 1$), the buffer also collapses, but damage only rises to a new resting level (53.9), because damage generation with an empty buffer stays below the repair peak. (c) Critical amplitude $\acrit$ versus relative capacity for the model (black), capacity-independent repair ($f \equiv 1$, orange) and smooth (softplus) overload of width $w = 1$ (blue) and $w = 2$ (purple). Grey, buffer-collapse regime of the model; dotted line, $A(b - \bo)$; dashed line, $\bo$. Values in Supplementary Table~\ref{tab:S1}.}
\label{fig:S7}
\end{figure}

\clearpage
\supnote{capacity thresholds}\label{note:thresholds}

This note derives the properties of the two capacity thresholds used in the main text. Capacity is treated as a fixed parameter $b$ (frozen capacity, Methods), stress is at background, so $X = cS_0$ and damage generation is
\begin{equation*}
G_0(b) = S_0 - \min(cS_0,\; bB_0),
\end{equation*}
which equals $(1-c)S_0$ for $b \ge cS_0/B_0$ and rises linearly to $S_0$ as $b \to 0$.

\paragraph{Shape of the repair target.} $\alpha(D)$ and $V(D)$ are logistic functions, and logistic functions are log-concave. A product of log-concave functions is log-concave, so $R^*(D, b) = R_{\max} f(b) \alpha(D) V(D)$ is log-concave and therefore unimodal in $D$. Because $f(b)$ multiplies the whole curve, the maximum lies at the same damage level for every $b$ and scales as $\Rpeak(b) = f(b)\,\Rpeak(1)$. For a given generation $G$, the equation $R^*(D, b) = G$ therefore has two roots if $G < \Rpeak(b)$ (a stable resting state on the rising flank and a saddle on the falling flank), one if $G = \Rpeak(b)$, and none if $G > \Rpeak(b)$.

\paragraph{Overload threshold $\bo$.} At rest, $X = cS_0$, and overload starts when $X > \theta B$, i.e.\ for $b < \bo = cS_0/(\theta B_0)$. This requires $cS_0 < \theta B_0$, so that the young cell is not overloaded at rest.

\paragraph{Repair threshold $\bfail$: existence and uniqueness.} Define the repair reserve
\begin{equation*}
h(b) = \Rpeak(b) - G_0(b) = f(b)\,\Rpeak(1) - G_0(b).
\end{equation*}
A resting state exists if and only if $h(b) > 0$. $f$ is strictly increasing in $b$ and $G_0$ is non-increasing, so $h$ is strictly increasing. At $b = 0$, $h(0) = -S_0 < 0$. If the young cell has a resting state, $h(1) > 0$, and $h$ has exactly one root $\bfail \in (0,1)$: the repair saddle-node. Numerically, $h$ is increasing on $[0,1]$ with one sign change, and $\bfail = 0.179$. If repair does not depend on capacity ($f \equiv 1$), $h(b) \ge \Rpeak(1) - S_0 = 93.6 > 0$ for all $b$, so there is no repair saddle-node and an empty buffer is not lethal.

\paragraph{Order of the thresholds.} Because $h$ is increasing, $\bo > \bfail$ if and only if $h(\bo) > 0$. For $\theta \le 1$, $\bo B_0 = cS_0/\theta \ge cS_0$, so $G_0(\bo) = (1-c)S_0$ and
\begin{equation*}
\bo > \bfail \quad\Longleftrightarrow\quad f(\bo)\,\Rpeak(1) > (1-c)\,S_0 .
\end{equation*}
With the parameters of Table~\ref{tab:params}, $f(\bo) = 0.545$ and $f(\bo)\Rpeak(1) = 61.9 > 10$. The criterion defines the boundary of the regime map in Fig.~\ref{fig:recovery}d.

\paragraph{Regimes.} In words, buffer overload comes first if, at the capacity where the buffer starts to be overloaded at rest, maximal repair still exceeds resting damage generation. $\bo$ increases with background stress and $\bfail$ with the capacity dependence of repair, so the order is reversed when repair is weak (small $R_{\max}$), depends steeply on capacity (large $K$ or $n$), or when background stress generates much damage relative to repair. With the other parameters of Table~\ref{tab:params}, buffer overload comes first at $S_0 = 20$ for $K < 0.58$. In the reference model ($\bo > \bfail$), chronic failure is buffer collapse, tolerance falls linearly with capacity once the collapse threshold is lower than the escalation threshold (Supplementary Note~\ref{note:lineartol}), and recovery does not slow before failure. In the other regime (for example $K = 0.65$, $\bfail = 0.346$), chronic failure is the repair saddle-node and occurs earlier without stress events ($t = 706$), recovery slows before failure (Supplementary Table~\ref{tab:S2}, lower block), and tolerance declines with capacity from the start and not linearly ($\acrit = 102$, 87, 61, 40 and 20 at $b = 1$, 0.84, 0.67, 0.56 and 0.45).

A population in this regime (1,500 cells, same stress events as the reference cohort, $K = 0.65$) still follows the Gompertz--Makeham law: it is preferred over Gompertz ($\Delta\mathrm{AIC} = 79$), logistic (81) and Weibull (521), with $\beta = 0.0098$ and $h_M = 5.3\times10^{-4}$, median lifespan 490 (interquartile range 348 to 597). The mechanism differs, however: only 3\% of failures occur with an empty buffer, and the median capacity at failure is 0.51. Failures are damage escalations throughout life, made more likely as capacity-dependent repair weakens. The Gompertz--Makeham form is therefore not specific to the buffer-collapse mechanism, but its interpretation in terms of two causes of failure (main text) holds only in the overload-first regime.

\paragraph{Buffer collapse below $\bo$.} Without intrinsic and damage-dependent loss ($\ell = \lambda = 0$) and at background stress, capacity changes only through overload,
\begin{equation*}
\frac{dB}{dt} = -\kappa\,\max(0,\; cS_0 - \theta B).
\end{equation*}
Above $\bo$ capacity stays constant. Below $\bo$, the margin $y = \theta B - cS_0 < 0$ obeys $dy/dt = \theta\kappa\,y$, so $y(t) = y_0\,e^{\theta\kappa t}$ and $B$ reaches zero ($y = -cS_0$) at
\begin{equation*}
t_c = \frac{1}{\theta\kappa}\,\ln\frac{cS_0}{\theta B_0\,(\bo - b)} .
\end{equation*}
Overload alone therefore empties the buffer in finite time from any capacity below $\bo$ (Supplementary Fig.~\ref{fig:Sthresholds}d), and the collapse time grows only logarithmically as the starting capacity approaches $\bo$ (numerically: $t_c = 35.9$, 21.5 and 11.5 for $b = 0.3115$, 0.3025 and 0.2625; the formula gives the same values to 0.01). In the full model, intrinsic and damage-dependent loss keep pushing capacity below $\bo$, so the collapse is not delayed indefinitely.

\begin{table}[htbp]
\centering\small
\caption{\textbf{Resting states at frozen capacity.} Maximal repair rate $f(b)\Rpeak(1)$, resting damage generation $G_0(b)$, stable resting damage $D_s$ and saddle $D_u$ (parameters of Table~\ref{tab:params}).}
\label{tab:Sthresholds}
\begin{tabular}{@{}cccccc@{}}
\toprule
$b$ & $f(b)$ & $f(b)\Rpeak(1)$ & $G_0(b)$ & $D_s$ & $D_u$ \\
\midrule
1.0 & 1.000 & 113.6 & 10.0 & 46.0 & 114.8 \\
0.75 & 0.983 & 111.7 & 10.0 & 46.2 & 114.7 \\
0.5 & 0.892 & 101.4 & 10.0 & 47.3 & 114.5 \\
0.3125 ($\bo$) & 0.545 & 61.9 & 10.0 & 52.9 & 113.4 \\
0.25 & 0.328 & 37.3 & 10.0 & 59.2 & 112.1 \\
0.2 & 0.166 & 18.9 & 12.0 & 74.1 & 109.1 \\
0.181 & 0.118 & 13.4 & 12.8 & 92.5 & 104.8 \\
\bottomrule
\end{tabular}
\end{table}

\begin{figure}[htbp]
\centering\includegraphics[width=\linewidth]{figS_thresholds.pdf}
\caption{\textbf{Resting states and thresholds in detail.} (a) Phase plane of damage and repair at full capacity. Nullclines $R = R^*(D)$ ($dR/dt = 0$) and $R = G_0$ ($dD/dt = 0$) intersect at the stable resting state (filled) and the saddle (open). The black curve through the saddle separates states that return to rest (blue) from states in which damage runs away (red). (b) Damage at equilibrium versus relative capacity $b$, with capacity treated as fixed: stable resting state (solid) and saddle (dashed) merge at the repair saddle-node $\bfail$ (dotted). Grey, capacities below the overload threshold $\bo$ (dashed), where the buffer is overloaded at rest and capacity cannot stay fixed. (c) Damage at equilibrium versus constant damage generation $G$ at full capacity; stable (solid) and saddle (dashed) branches meet in a saddle-node at $G = \Rpeak$ (grey dot). Dotted line, resting damage generation $G_0$. (d) Capacity at rest with only overload loss ($\ell = \lambda = 0$), starting just above and below $\bo$: above $\bo$ capacity stays constant, below it the buffer empties in finite time.}
\label{fig:Sthresholds}
\end{figure}

\clearpage
\supnote{critical amplitude and numerical robustness}\label{note:acrit}

Supplementary Table~\ref{tab:S1} lists $\acrit$ and the failure mode at each tested capacity. Halving the time step changed $\acrit$ by at most 0.02. For 300 cells with identical stress sequences, $\Delta t = 0.01$ and $\Delta t = 0.02$ gave median lifespans of 586.0 and 586.0, individual lifespans differed by at most 0.8 time units, and no cell changed survival classification.

\begin{table}[htbp]
\centering\small
\caption{\textbf{Critical amplitude and failure mode.} $\acrit$ for a single pulse ($\sigma = 3$) at fixed relative capacity $b$, with intrinsic and damage-dependent loss suspended during the test. $f \equiv 1$: capacity-independent repair. Smooth variants use a softplus overload of width $w$. 0.0 denotes failure without a pulse within the observation window.}
\label{tab:S1}
\begin{tabular}{@{}cclcccc@{}}
\toprule
$b$ & Model & Failure mode & $\Delta t$ halved & $f \equiv 1$ & Softplus, $w = 1$ & Softplus, $w = 2$ \\
\midrule
1.00 & 102.0 & damage escalation & 102.0 & 102.0 & 102.0 & 102.0 \\
0.90 & 101.5 & damage escalation & -- & 102.0 & 101.5 & 101.5 \\
0.80 & 100.7 & damage escalation & -- & 102.0 & 100.7 & 100.7 \\
0.75 & 98.4 & buffer collapse & -- & 102.0 & 97.1 & 89.4 \\
0.70 & 87.2 & buffer collapse & -- & 102.0 & 85.5 & 75.6 \\
0.60 & 64.7 & buffer collapse & 64.7 & 102.0 & 62.0 & 38.2 \\
0.50 & 42.2 & buffer collapse & -- & 101.2 & 36.0 & 0.0 \\
0.40 & 19.7 & buffer collapse & 19.7 & 96.1 & 0.0 & 0.0 \\
0.35 & 8.4 & buffer collapse & -- & 91.7 & 0.0 & 0.0 \\
0.33 & 3.9 & buffer collapse & 3.9 & 89.7 & 0.0 & 0.0 \\
0.32 & 1.7 & buffer collapse & -- & 88.5 & 0.0 & 0.0 \\
\bottomrule
\end{tabular}
\end{table}
\supnote{exact linear tolerance in the buffer-collapse regime}\label{note:lineartol}

With intrinsic and damage-dependent loss suspended, the buffer equations do not involve $D$ or $R$. Writing $x = X - cS_0$ and $y = \theta B - cS_0$ for a cell at rest at relative capacity $b$, the initial margin is $y_0 = \theta B_0(b - \bo)$, and a pulse $a\,g(t)$ gives
\begin{equation*}
\frac{dx}{dt} = \frac{c\,a\,g(t) - x}{\tau}, \qquad \frac{dy}{dt} = -\theta\kappa\,\max(0,\; x - y).
\end{equation*}
Both right-hand sides are positively homogeneous of degree one in $(a, x, y)$, so $(a, y_0) \to (ka, ky_0)$ maps solutions to scaled solutions. $y$ is non-increasing. If $y$ becomes negative, then after the pulse $x \to 0 > y$, so $dy/dt = \theta\kappa y < 0$ and $y$ diverges downwards; $B$ reaches zero in finite time, and because $\bo > \bfail$ the frozen damage equilibria then disappear and damage runs away. If $y$ stays non-negative, overload ends and the cell returns to rest at reduced capacity. Failure in this regime is therefore equivalent to $\min_t y(t) < 0$, and the threshold amplitude scales with $y_0$:
\begin{equation*}
\acrit = A\,(b - \bo).
\end{equation*}
$A$ depends on $c$, $\tau$, $\theta\kappa$, $B_0$ and the pulse shape. Numerically, a linear fit over the buffer-collapse regime gives $A = 225.0$ and an intercept at $b = 0.31250$, with residuals below $0.001$. The buffer equations alone give $a_B(b)/(b - \bo) = 225.0$ at $b = 0.70$, 0.60, 0.50 and 0.40 and 225.1 at $b = 0.35$, where the resolution of the bisection matters most, and $a_B$ is identical to the full model to two decimal places. The regime ends at $b = 0.753$, where the damage-escalation threshold (about 100) becomes lower than $A(b - \bo)$. With the softplus overload, the right-hand side for $y$ is no longer homogeneous and the relation holds only approximately (Table~\ref{tab:S1}).

\supnote{speed of the buffer response}\label{note:tau}

The constant (Makeham) term of the hazard exists only if, in young cells, damage escalation is reached at a smaller pulse amplitude than buffer collapse,
\begin{equation*}
a_D < A\,(1 - \bo).
\end{equation*}
Both sides depend on how fast the buffer is induced ($\tau$) relative to the width of stress events ($\sigma$). The resting states, $\bo$, $\bfail$, the event-free trajectory (failure at $t = 840$ for every $\tau$) and the recovery results do not, because at rest $X = cS_0$ for every $\tau$. We varied $\tau$ from 1 to 50 at $\sigma = 3$, with all other parameters as in Table~\ref{tab:params} (Supplementary Fig.~\ref{fig:Stau}, Supplementary Table~\ref{tab:Stau}).

\paragraph{Slow buffer.} With $\tau = 15$, a pulse just below the escalation threshold raises $X$ only from 10 to 27, below the overload threshold $\theta B_0 = 32$ of a young cell. No capacity is lost, and the absorbed stress $\min(X, B) = X$ does not depend on capacity. Most of the pulse becomes damage, and whether the cell survives is decided by repair.

\paragraph{Fast buffer.} With $\tau = 3$, $X$ follows the pulse and reaches 43 for a pulse of amplitude 85, above both $\theta B_0$ and $B_0$. The buffer is overloaded strongly and for long, and capacity falls from 40 to 16 in a single event. A fast buffer absorbs more of the pulse, so the escalation threshold itself rises (without overload loss, $\kappa = 0$: 125 at $\tau = 3$ compared with 102 at $\tau = 15$) and depends somewhat more on capacity (125 at $b = 1$ and 100 at $b = 0.6$, compared with 102 and 96). The larger effect is on buffer collapse: $A$ falls from 225 at $\tau = 15$ to 125 at $\tau = 3$ and 112 at $\tau = 1$, so the collapse threshold of a young cell, $A(1 - \bo)$, falls below the escalation threshold. For $\tau \le 5$, buffer collapse is the lower threshold at every capacity, $\acrit = A(b - \bo)$ from $b = 1$, and there is no phase of constant tolerance. A slower buffer raises $A$ and extends the escalation regime, which ends at $b = 0.89$, 0.753, 0.56 and 0.46 for $\tau = 10$, 15, 30 and 50. The linear law $\acrit = A(b - \bo)$ holds for every $\tau$; only its slope changes.

\paragraph{Populations.} Cohorts of 1,500 cells received the stress histories of the reference cohort. For $\tau \le 8$ the fitted Makeham constant was zero and the pure Gompertz model fitted as well as Gompertz--Makeham or better (for $\tau = 1$ and 3, Weibull and logistic hazards fitted best); at $\tau = 8$ the escalation regime is confined to $b > 0.97$ and leaves no detectable constant term. At $\tau = 10$ Gompertz and Gompertz--Makeham were indistinguishable ($\Delta\mathrm{AIC} = 1$), and for $\tau \ge 15$ Gompertz--Makeham was clearly preferred, with $\Delta\mathrm{AIC}$ to Gompertz rising from 81 to 940 at $\tau = 50$. The share of failures before $t = 300$ caused by buffer collapse fell from 86\% at $\tau = 1$ to 17\% at $\tau = 15$ and none at $\tau \ge 30$. A fast buffer shortened lifespan (median 279 at $\tau = 1$, 583 at $\tau = 15$, 711 at $\tau = 50$). The Gompertz rate predicted from the slope, $\beta = A(\tau)/(T_b\,\abar)$ with $T_b = 1167$ unchanged, matched the pure Gompertz fit where there was no Makeham term (0.0038 and 0.0038 at $\tau = 1$) and the Gompertz--Makeham rate where there was (0.0077 and 0.0084 at $\tau = 15$, 0.0181 and 0.0211 at $\tau = 50$), within 17\% for all $\tau$. The predicted Makeham constant $r\,e^{-a_D/\abar}$ underestimated the fitted one by 10 to 21\% for $\tau \ge 15$.

\paragraph{$\tau$ and $\sigma$.} The result is not determined by the ratio $\tau/\sigma$ alone. At $\tau/\sigma = 5$, the critical amplitude at full capacity was 77, 102 and 112, and the escalation regime ended at $b = 0.57$, 0.753 and 0.86, for $\sigma = 1.5$, 3 and 6. Narrow pulses also outrun the induction of repair ($\tau_R^{\uparrow} = 2$), which lowers the escalation threshold, whereas the collapse threshold depends on how far the buffer follows the pulse and on $\kappa$. At $\tau = 15$ and $\sigma = 6$ ($\tau/\sigma = 2.5$), buffer collapse is the lower threshold at every capacity. The criterion $a_D < A(1 - \bo)$ is general; $\tau/\sigma$ is its strongest but not its only determinant.

\begin{figure}[htbp]
\centering\includegraphics[width=\linewidth]{figS_tau.pdf}
\caption{\textbf{Speed of the buffer response.} Buffer induction time $\tau$ varied at $\sigma = 3$, other parameters as in Table~\ref{tab:params}. (a) Critical amplitude $\acrit$ versus relative capacity $b$; filled, damage escalation; open, buffer collapse; dashed, $\bo$. A faster buffer lowers the slope $A$ of the collapse line, and for $\tau \le 5$ buffer collapse is the lower threshold at every capacity. (b) Thresholds of a young cell ($b = 1$): buffer collapse $A(1 - \bo)$ and damage escalation (computed without overload loss, $\kappa = 0$). Grey, $\tau$ for which damage escalation is the lower threshold, so that a phase of constant tolerance exists. (c) Hazard of cohorts of 1,500 cells with identical stress histories (dots, bins of 50 time units with at least 50 cells at risk) and Gompertz--Makeham fits (lines). With $\tau = 3$ the hazard rises from the start, without a Makeham phase. (d) Failures by buffer collapse ($B < 0.05\,B_0$ at failure) before and after $t = 300$.}
\label{fig:Stau}
\end{figure}

\begin{table}[htbp]
\centering\small
\caption{\textbf{Speed of the buffer response.} $A$, slope of $\acrit = A(b - \bo)$ in the buffer-collapse regime; $A(1 - \bo)$, collapse threshold of a young cell; $a_D$, escalation threshold at $b = 1$ without overload loss ($\kappa = 0$); $b^*$, capacity at which buffer collapse becomes the lower threshold (--, at every capacity). Cohorts of 1,500 cells with the stress histories of the reference cohort: median lifespan, preferred hazard model (G, Gompertz; GM, Gompertz--Makeham; W, Weibull; P, logistic), $\Delta$AIC of Gompertz relative to Gompertz--Makeham (negative where Gompertz is preferred), fitted Makeham constant, Gompertz--Makeham rate with the prediction $A/(T_b\,\abar)$ in parentheses, and failures by buffer collapse before and after $t = 300$.}
\label{tab:Stau}
\resizebox{\linewidth}{!}{\begin{tabular}{@{}rrrrcrccccc@{}}
\toprule
$\tau$ & $A$ & $A(1 - \bo)$ & $a_D$ & $b^*$ & Median & Best & $\Delta$AIC G & GM $h_M$ & GM $\beta$ (pred.) & Collapse $t < 300$ / $\ge 300$ \\
\midrule
1 & 112.2 & 77.1 & 120.3 & -- & 279 & W & $-2$ & $\approx 0$ & 0.0038 (0.0038) & 86\% / 99\% \\
3 & 124.5 & 85.6 & 124.5 & -- & 329 & P & $-2$ & $\approx 0$ & 0.0042 (0.0043) & 84\% / 95\% \\
5 & 140.0 & 96.2 & 118.5 & -- & 383 & G & $-2$ & $\approx 0$ & 0.0045 (0.0048) & 79\% / 91\% \\
8 & 164.9 & 113.3 & 109.8 & 0.971 & 454 & G & $-2$ & $\approx 0$ & 0.0051 (0.0057) & 62\% / 89\% \\
10 & 181.9 & 125.1 & 106.5 & 0.890 & 498 & GM & 1 & $1.23\times10^{-4}$ & 0.0059 (0.0062) & 42\% / 88\% \\
15 & 225.0 & 154.7 & 102.0 & 0.753 & 583 & GM & 81 & $3.74\times10^{-4}$ & 0.0084 (0.0077) & 17\% / 82\% \\
20 & 268.4 & 184.5 & 99.6 & 0.667 & 622 & GM & 203 & $4.47\times10^{-4}$ & 0.0104 (0.0092) & 6\% / 79\% \\
30 & 355.1 & 244.1 & 97.1 & 0.564 & 670 & GM & 475 & $5.08\times10^{-4}$ & 0.0141 (0.0122) & 0\% / 73\% \\
50 & 528.1 & 363.0 & 95.0 & 0.463 & 711 & GM & 940 & $5.64\times10^{-4}$ & 0.0211 (0.0181) & 0\% / 69\% \\
\bottomrule
\end{tabular}}
\end{table}

\supnote{stochastic lifespans and hazard fits}\label{note:hazard}

This note collects the population simulations of the main text. Each condition comprises 1,500 cells under Poisson stress events (Methods). Besides the reference cohort, the conditions are intrinsic capacity loss ($\varphi = 1$), capacity-independent repair ($f \equiv 1$), repair reduced to 60\%, smooth (softplus) overload, five mean stress amplitudes $\abar$ and two other amplitude distributions with the same mean. Hazard models were fitted to individual lifespans by maximum likelihood with right censoring at $t = 3000$; confidence intervals are percentile bootstrap intervals over cells. A failure counts as buffer collapse if $B < 0.05\,B_0$ at failure and as damage escalation otherwise. Supplementary Table~\ref{tab:S4a} gives lifespan statistics, Supplementary Table~\ref{tab:S4b} the hazard fits and Supplementary Table~\ref{tab:S6} the dependence on the stress environment. Supplementary Fig.~\ref{fig:Spopulation} compares amplitude distributions.

\begin{figure}[htbp]
\centering\includegraphics[width=0.75\linewidth]{figS_population.pdf}
\caption{\textbf{Amplitude distribution of stress events.} Reference model with exponential, gamma (shape 2) and half-normal amplitude distributions of the same mean ($\abar = 25$). (a) Kaplan--Meier survival. (b) Hazard: dots, bins of 25 time units with at least 50 cells at risk; lines, Gompertz--Makeham fits. Distributions with fewer large amplitudes produce fewer early failures by damage escalation, so the constant Makeham term shrinks or vanishes, while the Gompertz rate hardly changes.}
\label{fig:Spopulation}
\end{figure}

\begin{table}[htbp]
\centering\small
\caption{\textbf{Lifespan statistics.} 1,500 cells per condition, Poisson stress events ($r = 0.02$, exponential amplitudes, $\abar = 25$), censoring at $t = 3000$. 95th-percentile lifespans with 95\% bootstrap CIs (2,000 resamples); not estimated where more than 5\% of cells are censored. Buffer collapse: fraction of failures with $B/B_0 < 0.05$ at failure (n/a where $B$ reaches zero without causing failure).}
\label{tab:S4a}
\resizebox{\linewidth}{!}{\begin{tabular}{@{}lcccccc@{}}
\toprule
Condition & Median (IQR) & CV & 95th pct.\ (95\% CI) & Alive at $t = 700$ & Censored & Buffer collapse \\
\midrule
Reference ($\varphi = 0$) & 583 (425--686) & 0.37 & 798 (783--807) & 22.2\% & 0.0\% & 73\% \\
$\varphi = 1$ & 597 (435--706) & 0.37 & 819 (809--833) & 26.3\% & 0.0\% & 73\% \\
$\varphi = 0$, $f \equiv 1$ & 1136 (662--1949) & 0.67 & censored & 72.9\% & 10.7\% & n/a \\
$\varphi = 1$, $f \equiv 1$ & 1139 (668--1954) & 0.67 & censored & 73.3\% & 10.7\% & n/a \\
$\varphi = 0$, repair 60\% & 325 (147--554) & 0.64 & 695 (684--705) & 4.4\% & 0.0\% & 23\% \\
$\varphi = 1$, repair 60\% & 326 (147--601) & 0.68 & 785 (775--802) & 12.9\% & 0.0\% & 18\% \\
$\varphi = 0$, smooth overload $w = 1$ & 558 (417--651) & 0.36 & 735 (729--741) & 12.2\% & 0.0\% & 76\% \\
\bottomrule
\end{tabular}}
\end{table}

\begin{table}[htbp]
\centering\small
\caption{\textbf{Hazard fits.} Maximum-likelihood fits to the cohorts in Table~\ref{tab:S4a}. GM, Gompertz--Makeham $h = h_M + h_0\,e^{\beta t}$. Gompertz $T_d$, doubling time of a pure Gompertz fit with 95\% bootstrap CI. $\Delta$AIC relative to the best model (G, Gompertz; GM, Gompertz--Makeham; W, Weibull; P, logistic/Perks).}
\label{tab:S4b}
\begin{tabular}{@{}lcccrrrr@{}}
\toprule
Condition & GM $\beta$ & GM $h_M$ & Gompertz $T_d$ (95\% CI) & G & GM & W & P \\
\midrule
Reference ($\varphi = 0$) & 0.0084 & $3.74\times10^{-4}$ & 112 (107--118) & 81 & 0 & 590 & 83 \\
$\varphi = 1$ & 0.0082 & $3.72\times10^{-4}$ & 116 (110--122) & 83 & 0 & 597 & 85 \\
$\varphi = 0$, $f \equiv 1$ & 0.0003 & $\approx 0$ & 2459 (2015--3099) & 42 & 44 & 16 & 0 \\
$\varphi = 1$, $f \equiv 1$ & 0.0003 & $\approx 0$ & 2413 (1994--3037) & 43 & 45 & 18 & 0 \\
$\varphi = 0$, repair 60\% & 0.0143 & $2.09\times10^{-3}$ & 234 (215--253) & 233 & 0 & 434 & 235 \\
$\varphi = 1$, repair 60\% & 0.0116 & $2.06\times10^{-3}$ & 307 (281--334) & 187 & 0 & 338 & 189 \\
$\varphi = 0$, smooth $w = 1$ & 0.0107 & $4.48\times10^{-4}$ & 98 (93--103) & 140 & 0 & 716 & 142 \\
\bottomrule
\end{tabular}
\end{table}

\begin{table}[htbp]
\centering\small
\caption{\textbf{Stress environment and amplitude distribution.} Reference model ($\varphi = 0$). Gompertz--Makeham maximum-likelihood fits; predicted values in parentheses from the analytic approximation: Makeham $h_M = r\,e^{-a_D/\abar}$ with $a_D = 102.0$, initial Gompertz hazard $h_0 = r\,e^{-A(1-\bo)/\abar}$, rate $\beta = \gamma/\abar$ with $\gamma = 0.193$. Predictions are given only for exponential amplitudes, for which the approximation yields the Gompertz--Makeham form; for other distributions the probability that an event exceeds $\acrit$ is not an exponential function of $\acrit$. $\Delta$AIC Gompertz: AIC of the pure Gompertz fit minus that of the Gompertz--Makeham fit (negative where Gompertz is preferred). Across the five exponential environments, $\ln h_0$ versus $\beta$ has slope $-790$ (predicted $-802$); pure Gompertz fits give $-759$.}
\label{tab:S6}
\resizebox{\linewidth}{!}{\begin{tabular}{@{}lcccccc@{}}
\toprule
Condition & Median & CV & GM $h_0$ (pred.) & GM $\beta$ (pred.) & GM $h_M$ (pred.) & $\Delta$AIC Gompertz \\
\midrule
$\abar = 15$, exponential & 724 & 0.17 & $3.62\times10^{-7}$ ($6.64\times10^{-7}$) & 0.0140 (0.0129) & $4.85\times10^{-5}$ ($2.23\times10^{-5}$) & 63 \\
$\abar = 20$, exponential & 654 & 0.26 & $8.14\times10^{-6}$ ($8.74\times10^{-6}$) & 0.0100 (0.0096) & $1.43\times10^{-4}$ ($1.22\times10^{-4}$) & 63 \\
$\abar = 25$, exponential & 583 & 0.37 & $2.94\times10^{-5}$ ($4.11\times10^{-5}$) & 0.0084 (0.0077) & $3.74\times10^{-4}$ ($3.38\times10^{-4}$) & 81 \\
$\abar = 30$, exponential & 494 & 0.45 & $8.92\times10^{-5}$ ($1.15\times10^{-4}$) & 0.0070 (0.0064) & $5.79\times10^{-4}$ ($6.68\times10^{-4}$) & 51 \\
$\abar = 40$, exponential & 346 & 0.59 & $2.51\times10^{-4}$ ($4.18\times10^{-4}$) & 0.0057 (0.0048) & $1.25\times10^{-3}$ ($1.56\times10^{-3}$) & 26 \\
$\abar = 25$, gamma (shape 2) & 616 & 0.25 & $2.12\times10^{-5}$ & 0.0091 & $5.43\times10^{-5}$ & 7 \\
$\abar = 25$, half-normal & 605 & 0.24 & $3.25\times10^{-5}$ & 0.0085 & $\approx 0$ & $-2$ \\
\bottomrule
\end{tabular}}
\end{table}

\supnote{repair impairment}\label{note:repairimp}

Without stress events (Supplementary Table~\ref{tab:S5}) and with damage-driven capacity loss ($\varphi = 0$, $\lambda$ fixed at its value in the reference model), weaker repair raises resting damage and thereby accelerates capacity erosion, advancing failure. With intrinsic capacity loss ($\varphi = 1$), failure time is set by the fixed rate of capacity decline and is almost unaffected. Under random stress events, both forms of capacity loss give nearly the same median lifespan but differ in the late-life tail, and repair impairment changes the shape of the survival curve (Supplementary Fig.~\ref{fig:S10}; lifespan statistics and fits in Supplementary Tables~\ref{tab:S4a} and~\ref{tab:S4b}).

\begin{table}[htbp]
\centering\small
\caption{\textbf{Event-free failure time under repair impairment.}}
\label{tab:S5}
\begin{tabular}{@{}cccc@{}}
\toprule
$R_{\max}$ (\% of ref.) & Resting damage ($b = 1$) & Failure time, $\varphi = 0$ & Failure time, $\varphi = 1$ \\
\midrule
100\% & 46.0 & 839.6 & 858.8 \\
80\% & 48.5 & 798.4 & 858.5 \\
60\% & 51.8 & 749.5 & 858.1 \\
\bottomrule
\end{tabular}
\end{table}

\begin{figure}[htbp]
\centering\includegraphics[width=\linewidth]{figS_scaling.pdf}
\caption{\textbf{Repair impairment and temporal scaling.} (a) Kaplan--Meier survival with damage-driven ($\varphi = 0$) and intrinsic ($\varphi = 1$) capacity loss, with full repair (thin) and with repair reduced to 60\% ($R_{\max} = 72$, thick). Triangles, 95th-percentile lifespan with impaired repair (695 and 785). Medians coincide; the late-life tail differs. (b) Survival against age rescaled by median lifespan. Intrinsic and damage-driven capacity loss superimpose (Kolmogorov--Smirnov distance 0.02); repair impairment to 60\% (0.36) and changes in mean stress amplitude ($\abar = 15$: 0.28; $\abar = 40$: 0.26) change the shape of the curve.}
\label{fig:S10}
\end{figure}

\supnote{linear analysis of recovery}\label{note:recovery}

For fixed capacity and constant damage generation, the damage--repair subsystem has the resting state $(D_s, G_0)$. Because the repair delay differs between induction ($\tau_R^{\uparrow}$) and switch-off ($\tau_R^{\downarrow}$), the vector field is only piecewise smooth, and the linearization differs on the two sides of the switching line $R = R^*(D)$:
\begin{equation*}
\frac{d}{dt}\begin{pmatrix}\delta D\\ \delta R\end{pmatrix} =
\begin{pmatrix} 0 & -1 \\ R^{*\prime}/\tau & -1/\tau \end{pmatrix}
\begin{pmatrix}\delta D\\ \delta R\end{pmatrix},
\qquad \tau = \tau_R^{\uparrow} \text{ or } \tau_R^{\downarrow},
\end{equation*}
where $R^{*\prime} = \partial R^*/\partial D$ at $D_s$. On both sides the trace is negative and the determinant is $R^{*\prime}/\tau$, so the resting state is stable for $R^{*\prime} > 0$ and a saddle for $R^{*\prime} < 0$. The eigenvalues are
\begin{equation*}
\mu = -\frac{1}{2\tau} \pm \sqrt{\frac{1}{4\tau^2} - \frac{R^{*\prime}}{\tau}}.
\end{equation*}
On the induction side ($\tau = 2$) they are complex at rest, but trajectories leave this side before completing a rotation: once damage falls, repair exceeds its target and the switch-off side applies. On the switch-off side ($\tau = 0.2$) the eigenvalues are real as long as $R^{*\prime} < 1/(4\tau_R^{\downarrow}) = 1.25$, which holds at every capacity ($R^{*\prime} \le 0.92$), so damage returns to rest without overshoot. For $\tau_R^{\downarrow} \to 0$ the slow eigenvalue tends to $\mu = -R^{*\prime}$: repair follows its target, $R \approx R^*(D)$, and $d\,\delta D/dt \approx -R^{*\prime}\,\delta D$. The relaxation time $1/|\mu|$ is therefore set by the slope of the repair target at rest. It is 0.83 at full capacity and diverges at the repair saddle-node, where $R^{*\prime} \to 0$.

The finite-perturbation measures follow this time scale. The recovery time after a damage perturbation (3.7 at full capacity) consists of a short induction phase on the $\tau_R^{\uparrow}$ side and the decay $\ln(20)/|\mu| \approx 2.5$ to the 5\% band. After a small stress pulse, the buffer remains elevated and lowers damage generation below $G_0$ for a while, so damage first falls below its resting value. The time to its first return within 5\% of the maximal deviation behaves like the recovery time after a damage perturbation: it stays constant in the reference model and rises near $\bfail$ for $K = 0.65$ (Supplementary Table~\ref{tab:S2}).

\paragraph{Why capacity hardly affects recovery.} At rest, $R^*(D_s) = G_0$. Because $R^* = R_{\max} f(b) \alpha(D) V(D)$ and the logistic functions satisfy $\alpha' = \ka \alpha(1-\alpha)$ and $V' = -\kf V(1-V)$, the slope of the repair target at rest is
\begin{equation*}
R^{*\prime}(D_s) = G_0\,\big[\ka\,(1 - \alpha(D_s)) - \kf\,(1 - V(D_s))\big].
\end{equation*}
The capacity factor $f(b)$ does not appear: capacity affects recovery only through the position of the resting damage $D_s$. As long as $D_s$ lies low on the rising flank of the repair target, $\alpha(D_s)$ is small, $V(D_s) \approx 1$, and $R^{*\prime} \approx G_0\ka$, whatever the capacity. In the reference model, $D_s$ rises only from 46.0 to 52.9 between $b = 1$ and $\bo$, and $R^{*\prime}$ falls only from 0.917 to 0.85. Recovery slows only when $D_s$ approaches the peak of the repair target, where the bracket tends to zero; this happens only close to $\bfail$ and therefore only if $\bfail > \bo$.

\begin{table}[htbp]
\centering\small
\caption{\textbf{Recovery at frozen capacity.} Resting damage $D_s$, slope of the repair target $R^{*\prime}$ at rest, relaxation time $1/|\mu|$ (slow eigenvalue on the switch-off side), recovery time after a damage perturbation of 2, first-return time after a small stress pulse ($a = 2$, $\sigma = 3$), and critical amplitude. Upper block, reference model ($K = 0.3$; $\bo = 0.3125$, $\bfail = 0.179$). Lower block, $K = 0.65$ ($\bfail = 0.346$).}
\label{tab:S2}
\resizebox{\linewidth}{!}{\begin{tabular}{@{}ccccccc@{}}
\toprule
$b$ & $D_s$ & $R^{*\prime}$ & $1/|\mu|$ & Recovery time & First return & $\acrit$ \\
\midrule
\multicolumn{7}{@{}l}{\emph{Model ($K = 0.3$)}}\\
1.000 & 46.0 & 0.917 & 0.83 & 3.68 & 6.20 & 102.0 \\
0.826 & 46.1 & 0.916 & 0.83 & 3.68 & 6.20 & 101.0 \\
0.652 & 46.4 & 0.914 & 0.83 & 3.69 & 6.21 & 76.5 \\
0.478 & 47.5 & 0.905 & 0.84 & 3.73 & 6.20 & 37.3 \\
0.362 & 50.2 & 0.879 & 0.88 & 3.84 & 6.19 & 11.3 \\
0.333 & 51.6 & 0.863 & 0.90 & 3.91 & 6.19 & 4.5 \\
0.318 & 52.5 & 0.851 & 0.92 & 3.97 & 6.18 & 1.1 \\
\midrule
\multicolumn{7}{@{}l}{\emph{$K = 0.65$}}\\
1.000 & 46.0 & 0.917 & 0.83 & 3.68 & 6.20 & 102.0 \\
0.835 & 47.6 & 0.903 & 0.84 & 3.73 & 6.20 & 86.9 \\
0.671 & 51.3 & 0.867 & 0.90 & 3.89 & 6.18 & 61.4 \\
0.561 & 56.0 & 0.802 & 1.00 & 4.21 & 6.17 & 39.9 \\
0.451 & 64.9 & 0.625 & 1.37 & 5.38 & 6.24 & 19.7 \\
0.397 & 73.3 & 0.419 & 2.17 & 7.94 & 6.86 & 10.8 \\
0.377 & 78.4 & 0.301 & 3.11 & 10.91 & 8.03 & 7.6 \\
0.366 & 82.1 & 0.230 & 4.14 & 14.17 & 9.59 & 5.9 \\
0.356 & 87.5 & 0.148 & 6.56 & 21.73 & 13.57 & 3.9 \\
0.351 & 91.7 & 0.102 & 9.62 & 31.30 & 19.57 & 2.6 \\
\bottomrule
\end{tabular}}
\end{table}

\end{document}
