## Supplementary figures and images for "Declining cellular stress tolerance links protective capacity loss to abrupt failure and aging"

### fig1_model.pdf

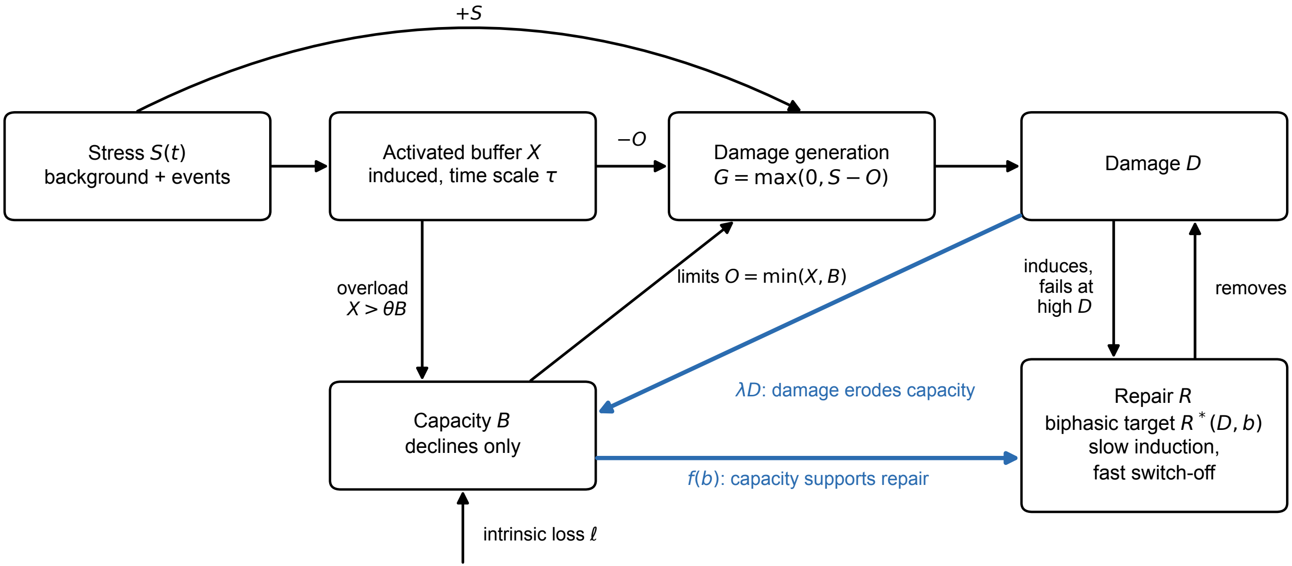

$+S$
Stress $S(t)$
background + events
Activated buffer $X$
induced, time scale $\tau$
$-O$
Damage generation
$G = \max(0, S - O)$
Damage $D$
overload
$X > \theta B$
limits $O = \min(X, B)$
induces,
fails at
high $D$
removes
$\lambda D$: damage erodes capacity
Capacity $B$
declines only
$f(b)$: capacity supports repair
Repair $R$
biphasic target $R^*(D, b)$
slow induction,
fast switch-off
intrinsic loss $\ell$

### fig2_resting_ageing.pdf

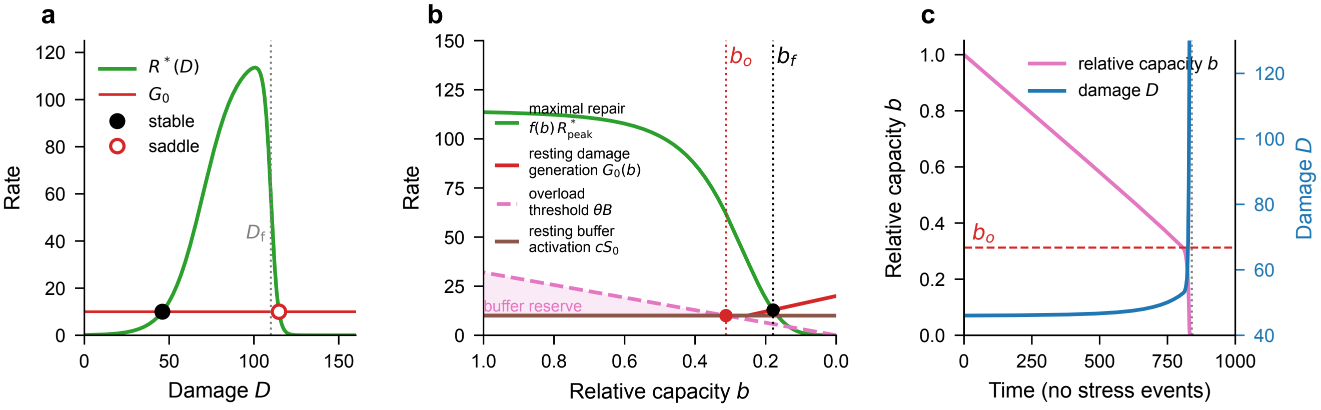

a
Rate
0
20
40
60
80
100
120
0
50
100
150
Damage $D$
$R^*(D)$
$G_0$
stable
saddle
$D_f$
b
Rate
0
25
50
75
100
125
150
1.0
0.8
0.6
0.4
0.2
0.0
Relative capacity $b$
$b_o$
$b_f$
maximal repair $f(b) R^*_{peak}$
resting damage generation $G_0(b)$
overload threshold $\theta B$
resting buffer activation $cS_0$
buffer reserve
c
Relative capacity $b$
0.0
0.2
0.4
0.6
0.8
1.0
0
250
500
750
1000
Time (no stress events)
relative capacity $b$
damage $D$
$b_o$
40
60
80
100
120
Damage $D$

### fig3_tolerance.pdf

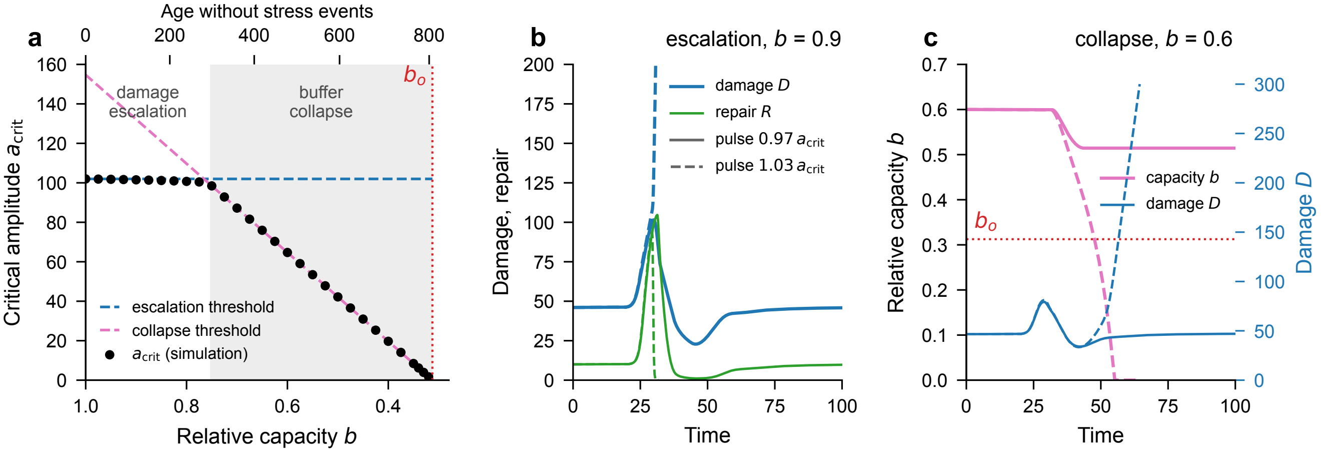

a
Age without stress events
0 200 400 600 800
Critical amplitude $a_{crit}$
0 20 40 60 80 100 120 140 160
damage escalation
buffer collapse
$b_o$
escalation threshold
collapse threshold
$a_{crit}$ (simulation)
1.0 0.8 0.6 0.4
Relative capacity $b$
b
escalation, $b = 0.9$
Damage, repair
0 25 50 75 100 125 150 175 200
damage $D$
repair $R$
pulse $0.97\,a_{crit}$
pulse $1.03\,a_{crit}$
0 25 50 75 100
Time
c
collapse, $b = 0.6$
Relative capacity $b$
0.0 0.1 0.2 0.3 0.4 0.5 0.6 0.7
capacity $b$
damage $D$
$b_o$
Damage $D$
0 50 100 150 200 250 300
0 25 50 75 100
Time

### fig4_routes.pdf

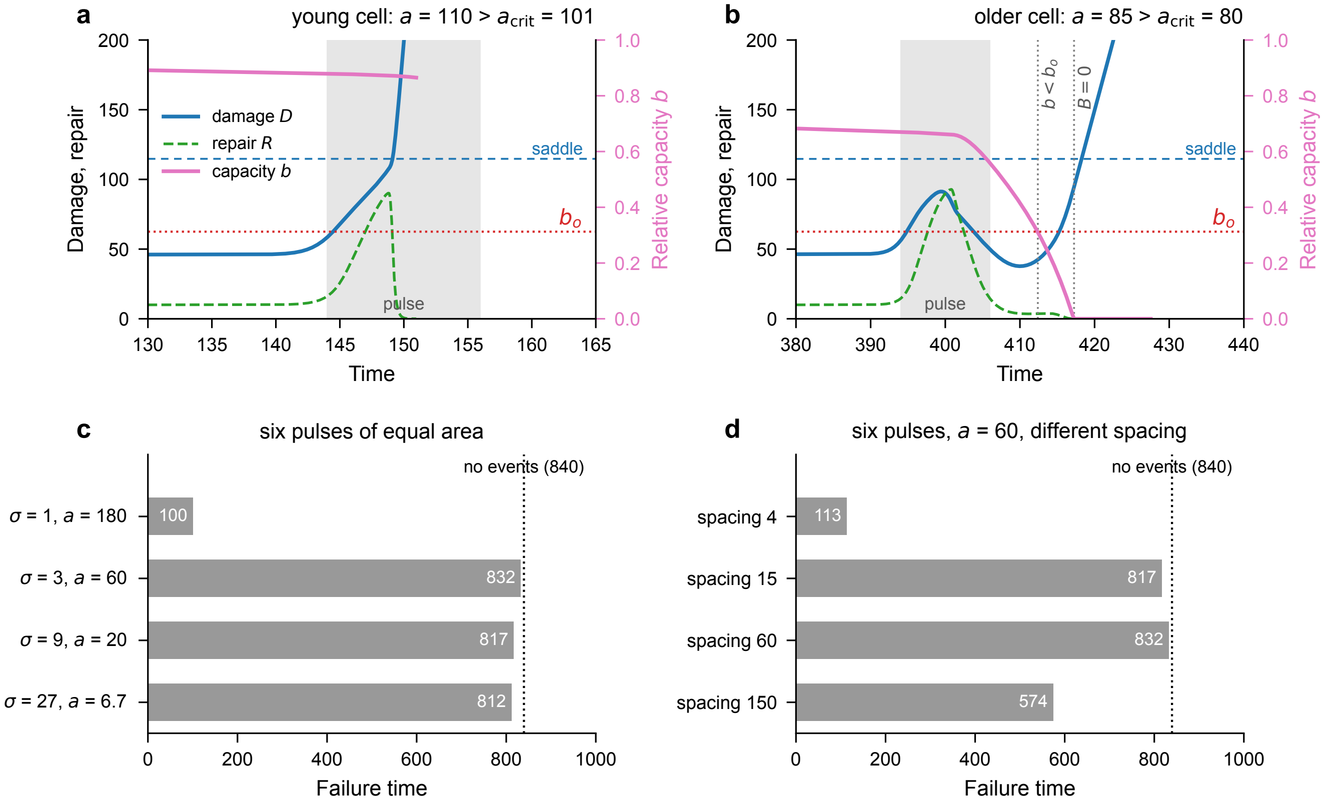

a
young cell: $a$ = 110 > $a_{crit}$ = 101
Damage, repair
200
150
100
50
0
damage $D$
repair $R$
capacity $b$
saddle
$b_o$
pulse
130 135 140 145 150 155 160 165
Time
1.0
0.8
0.6
0.4
0.2
0.0
Relative capacity $b$
b
older cell: $a$ = 85 > $a_{crit}$ = 80
Damage, repair
200
150
100
50
0
$b < b_o$
$B = 0$
saddle
$b_o$
pulse
380 390 400 410 420 430 440
Time
1.0
0.8
0.6
0.4
0.2
0.0
Relative capacity $b$
c
six pulses of equal area
no events (840)
$\sigma$ = 1, $a$ = 180
100
$\sigma$ = 3, $a$ = 60
832
$\sigma$ = 9, $a$ = 20
817
$\sigma$ = 27, $a$ = 6.7
812
0 200 400 600 800 1000
Failure time
d
six pulses, $a$ = 60, different spacing
no events (840)
spacing 4
113
spacing 15
817
spacing 60
832
spacing 150
574
0 200 400 600 800 1000
Failure time

### fig5_recovery.pdf

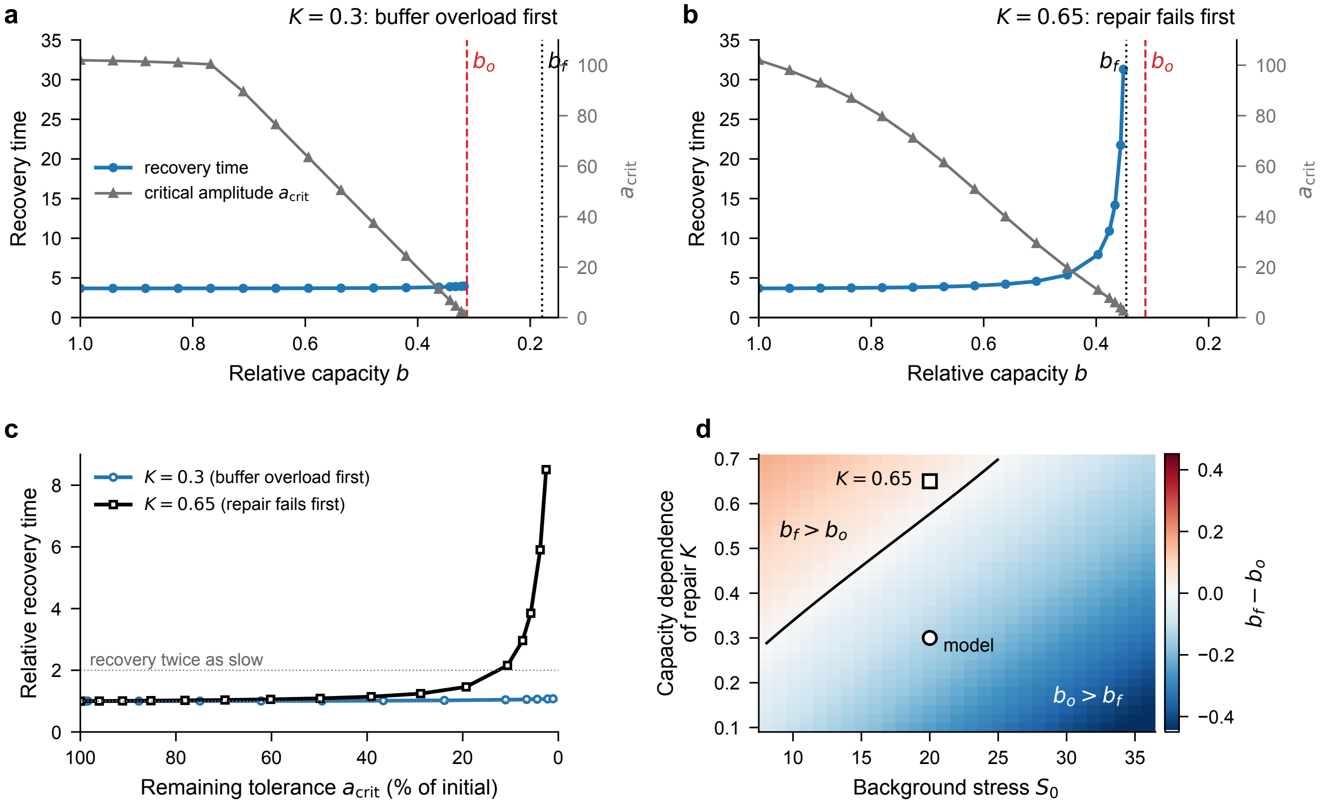

a
$K = 0.3$: buffer overload first
Recovery time
35
30
25
20
15
10
5
0
recovery time
critical amplitude $a_{crit}$
$b_o$
$b_f$
$a_{crit}$
100
80
60
40
20
0
1.0
0.8
0.6
0.4
0.2
Relative capacity $b$
b
$K = 0.65$: repair fails first
Recovery time
35
30
25
20
15
10
5
0
$b_f$
$b_o$
$a_{crit}$
100
80
60
40
20
0
1.0
0.8
0.6
0.4
0.2
Relative capacity $b$
c
Relative recovery time
8
6
4
2
0
$K = 0.3$ (buffer overload first)
$K = 0.65$ (repair fails first)
recovery twice as slow
100
80
60
40
20
0
Remaining tolerance $a_{crit}$ (% of initial)
d
Capacity dependence of repair $K$
0.7
0.6
0.5
0.4
0.3
0.2
0.1
$K = 0.65$
$b_f > b_o$
model
$b_o > b_f$
10
15
20
25
30
35
Background stress $S_0$
$b_f - b_o$
0.4
0.2
0.0
−0.2
−0.4

### fig6_survival.pdf

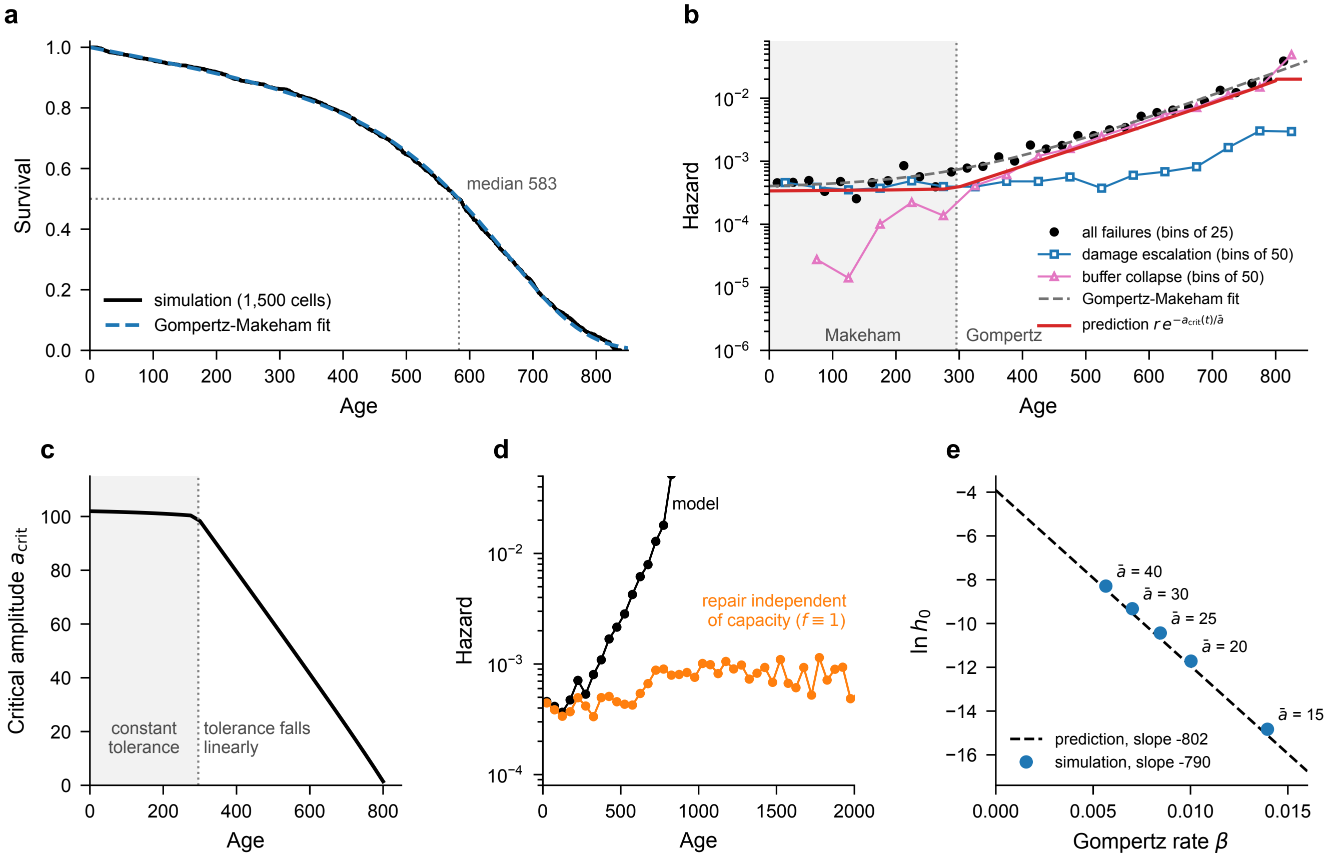

a
Survival
1.0
0.8
0.6
0.4
0.2
0.0
0 100 200 300 400 500 600 700 800
Age
median 583
simulation (1,500 cells)
Gompertz-Makeham fit

b
Hazard
$10^{-2}$
$10^{-3}$
$10^{-4}$
$10^{-5}$
$10^{-6}$
0 100 200 300 400 500 600 700 800
Age
Makeham
Gompertz
all failures (bins of 25)
damage escalation (bins of 50)
buffer collapse (bins of 50)
Gompertz-Makeham fit
prediction $r\,e^{-a_{\mathrm{crit}}(t)/\bar{a}}$

c
Critical amplitude $a_{\mathrm{crit}}$
100
80
60
40
20
0
0 200 400 600 800
Age
constant tolerance
tolerance falls linearly

d
Hazard
$10^{-2}$
$10^{-3}$
$10^{-4}$
0 500 1000 1500 2000
Age
model
repair independent of capacity ($f \equiv 1$)

e
$\ln h_0$
−4
−6
−8
−10
−12
−14
−16
0.000 0.005 0.010 0.015
Gompertz rate $\beta$
$\bar{a}$ = 40
$\bar{a}$ = 30
$\bar{a}$ = 25
$\bar{a}$ = 20
$\bar{a}$ = 15
prediction, slope -802
simulation, slope -790

### figS1_stress.pdf

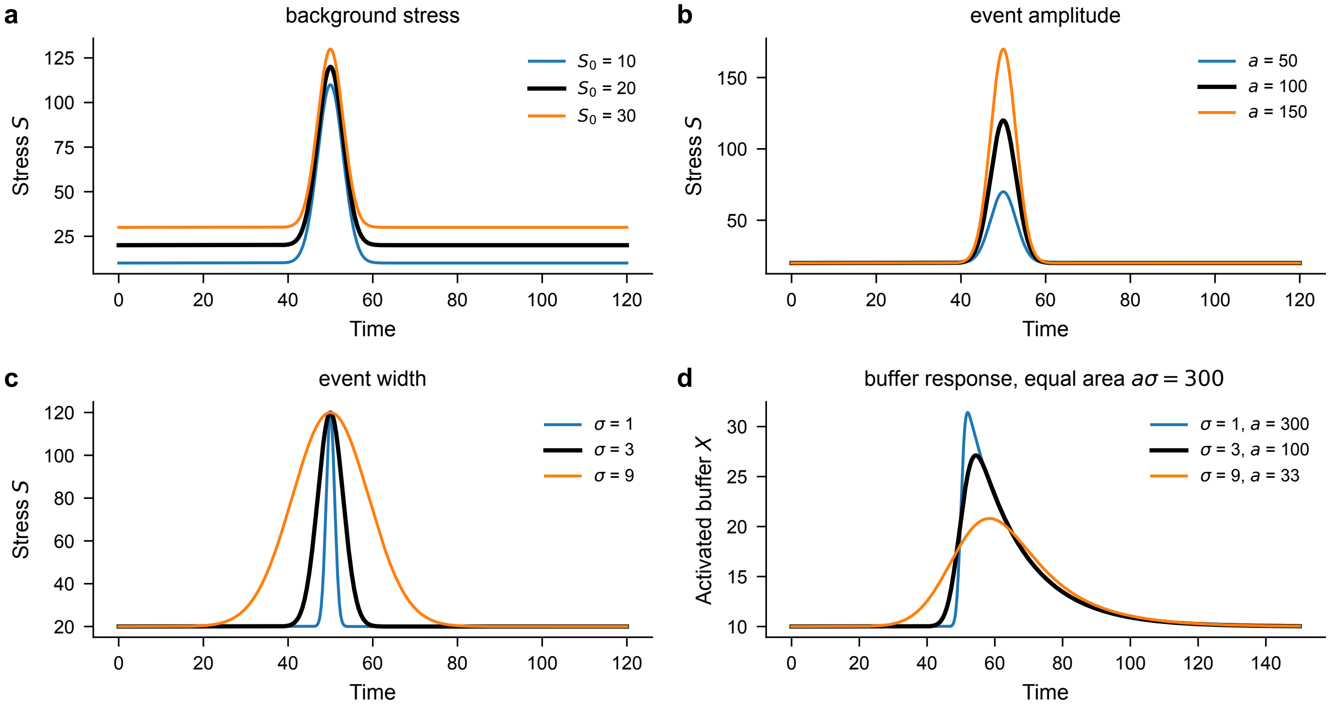

a
background stress
Stress $S$
125
100
75
50
25
0 20 40 60 80 100 120
Time
$S_0$ = 10
$S_0$ = 20
$S_0$ = 30
b
event amplitude
Stress $S$
150
100
50
0 20 40 60 80 100 120
Time
$a$ = 50
$a$ = 100
$a$ = 150
c
event width
Stress $S$
120
100
80
60
40
20
0 20 40 60 80 100 120
Time
$\sigma$ = 1
$\sigma$ = 3
$\sigma$ = 9
d
buffer response, equal area $a\sigma = 300$
Activated buffer $X$
30
25
20
15
10
0 20 40 60 80 100 120 140
Time
$\sigma$ = 1, $a$ = 300
$\sigma$ = 3, $a$ = 100
$\sigma$ = 9, $a$ = 33

### figS2_activation.pdf

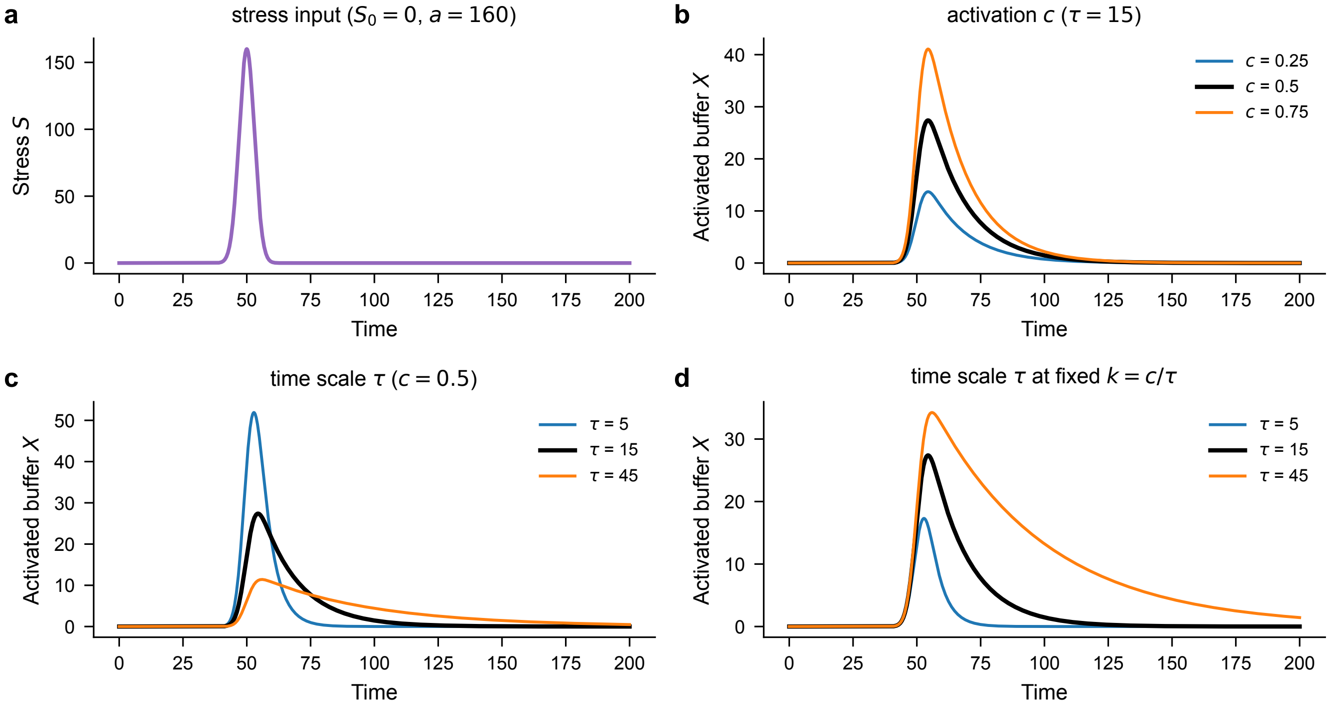

a
stress input ($S_0 = 0$, $a = 160$)
Stress $S$
150
100
50
0
0 25 50 75 100 125 150 175 200
Time
b
activation $c$ ($\tau = 15$)
Activated buffer $X$
40
30
20
10
0
0 25 50 75 100 125 150 175 200
Time
$c$ = 0.25
$c$ = 0.5
$c$ = 0.75
c
time scale $\tau$ ($c = 0.5$)
Activated buffer $X$
50
40
30
20
10
0
0 25 50 75 100 125 150 175 200
Time
$\tau$ = 5
$\tau$ = 15
$\tau$ = 45
d
time scale $\tau$ at fixed $k = c/\tau$
Activated buffer $X$
30
20
10
0
0 25 50 75 100 125 150 175 200
Time
$\tau$ = 5
$\tau$ = 15
$\tau$ = 45

### figS3_capacity.pdf

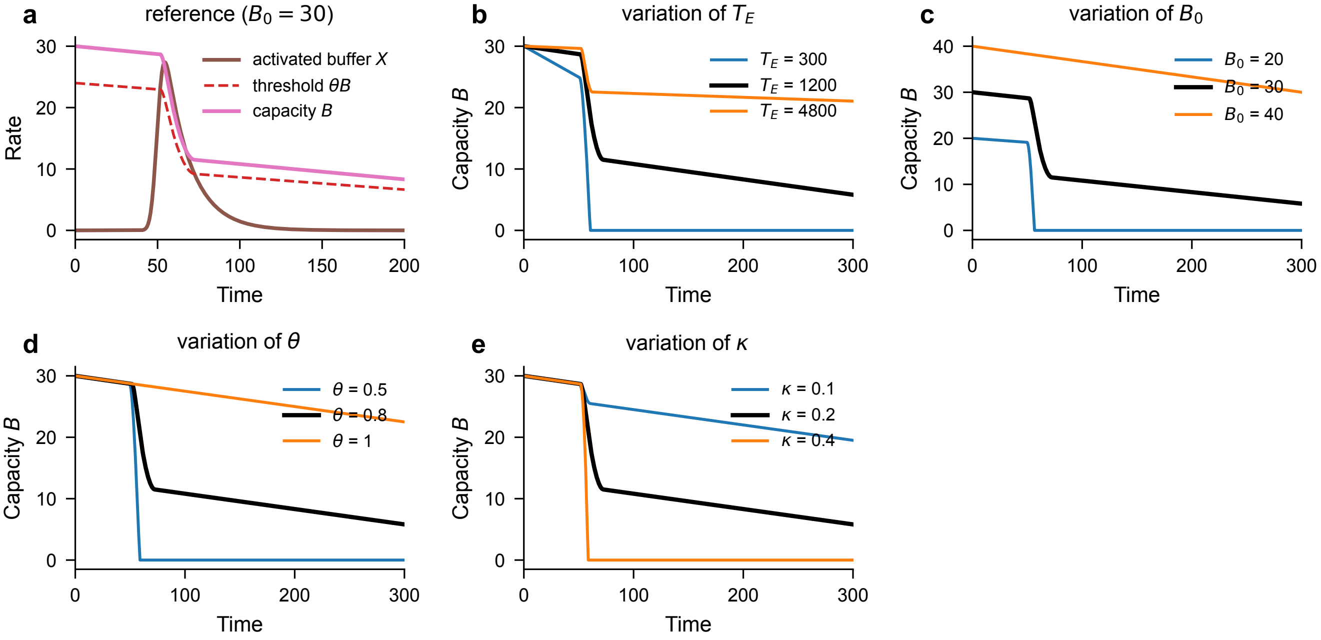

a
reference ($B_0 = 30$)
Rate
30
20
10
0
activated buffer $X$
threshold $\theta B$
capacity $B$
0 50 100 150 200
Time
b
variation of $T_E$
Capacity $B$
30
20
10
0
$T_E$ = 300
$T_E$ = 1200
$T_E$ = 4800
0 100 200 300
Time
c
variation of $B_0$
Capacity $B$
40
30
20
10
0
$B_0$ = 20
$B_0$ = 30
$B_0$ = 40
0 100 200 300
Time
d
variation of $\theta$
Capacity $B$
30
20
10
0
$\theta$ = 0.5
$\theta$ = 0.8
$\theta$ = 1
0 100 200 300
Time
e
variation of $\kappa$
Capacity $B$
30
20
10
0
$\kappa$ = 0.1
$\kappa$ = 0.2
$\kappa$ = 0.4
0 100 200 300
Time

### figS4_buffer_lifetime.pdf

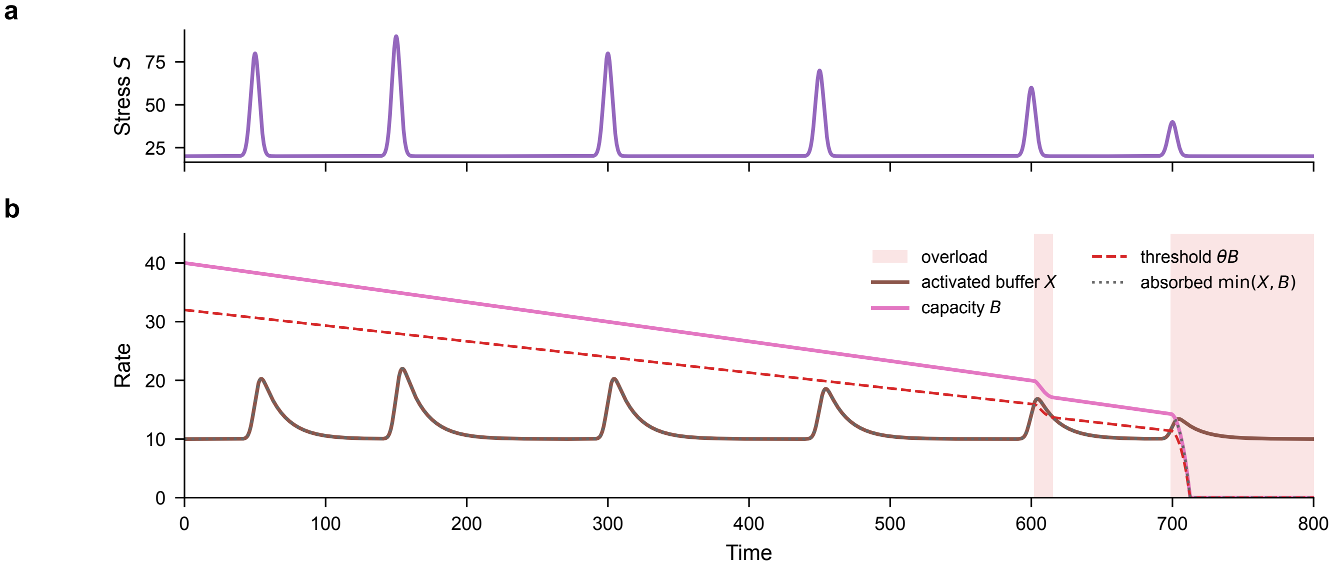

a
Stress $S$
75
50
25
b
Rate
40
30
20
10
0
overload
activated buffer $X$
capacity $B$
threshold $\theta B$
absorbed $\min(X, B)$
0
100
200
300
400
500
600
700
800
Time

### figS5_repair_target.pdf

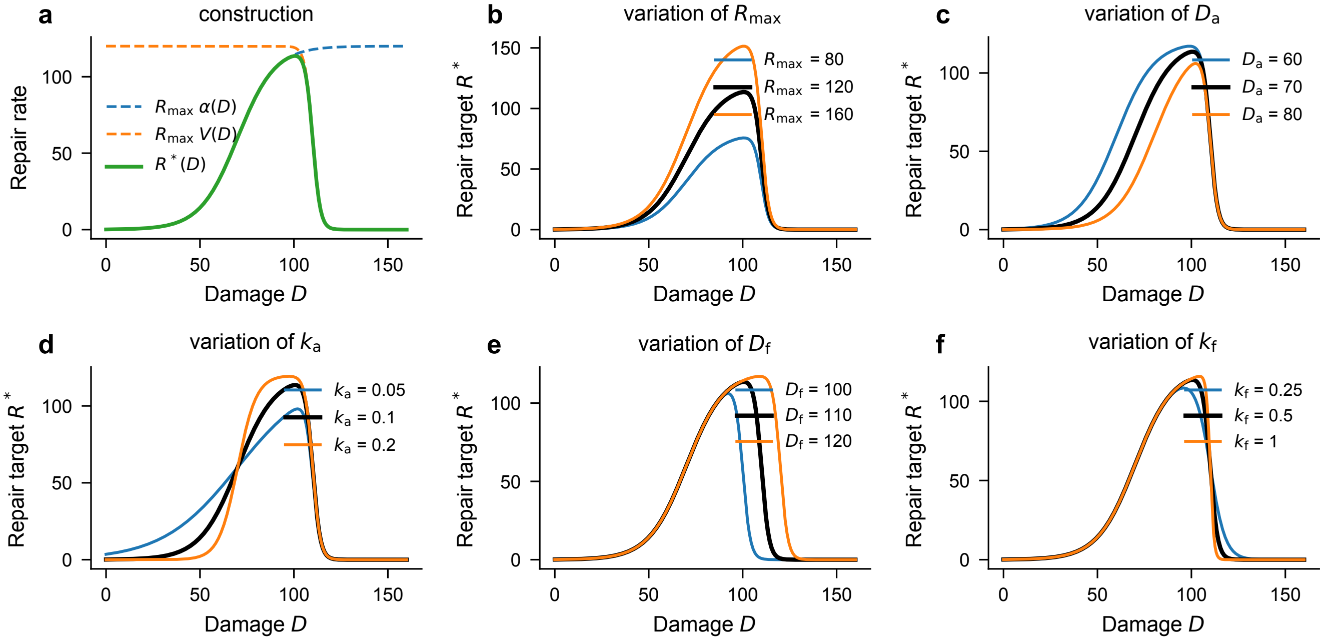

a
construction
Repair rate
0
50
100
$R_{max}\,\alpha(D)$
$R_{max}\,V(D)$
$R^*(D)$
0
50
100
150
Damage $D$
b
variation of $R_{max}$
Repair target $R^*$
0
50
100
150
$R_{max} = 80$
$R_{max} = 120$
$R_{max} = 160$
0
50
100
150
Damage $D$
c
variation of $D_a$
Repair target $R^*$
0
50
100
$D_a = 60$
$D_a = 70$
$D_a = 80$
0
50
100
150
Damage $D$
d
variation of $k_a$
Repair target $R^*$
0
50
100
$k_a = 0.05$
$k_a = 0.1$
$k_a = 0.2$
0
50
100
150
Damage $D$
e
variation of $D_f$
Repair target $R^*$
0
50
100
$D_f = 100$
$D_f = 110$
$D_f = 120$
0
50
100
150
Damage $D$
f
variation of $k_f$
Repair target $R^*$
0
50
100
$k_f = 0.25$
$k_f = 0.5$
$k_f = 1$
0
50
100
150
Damage $D$

### figS6_repair_lag.pdf

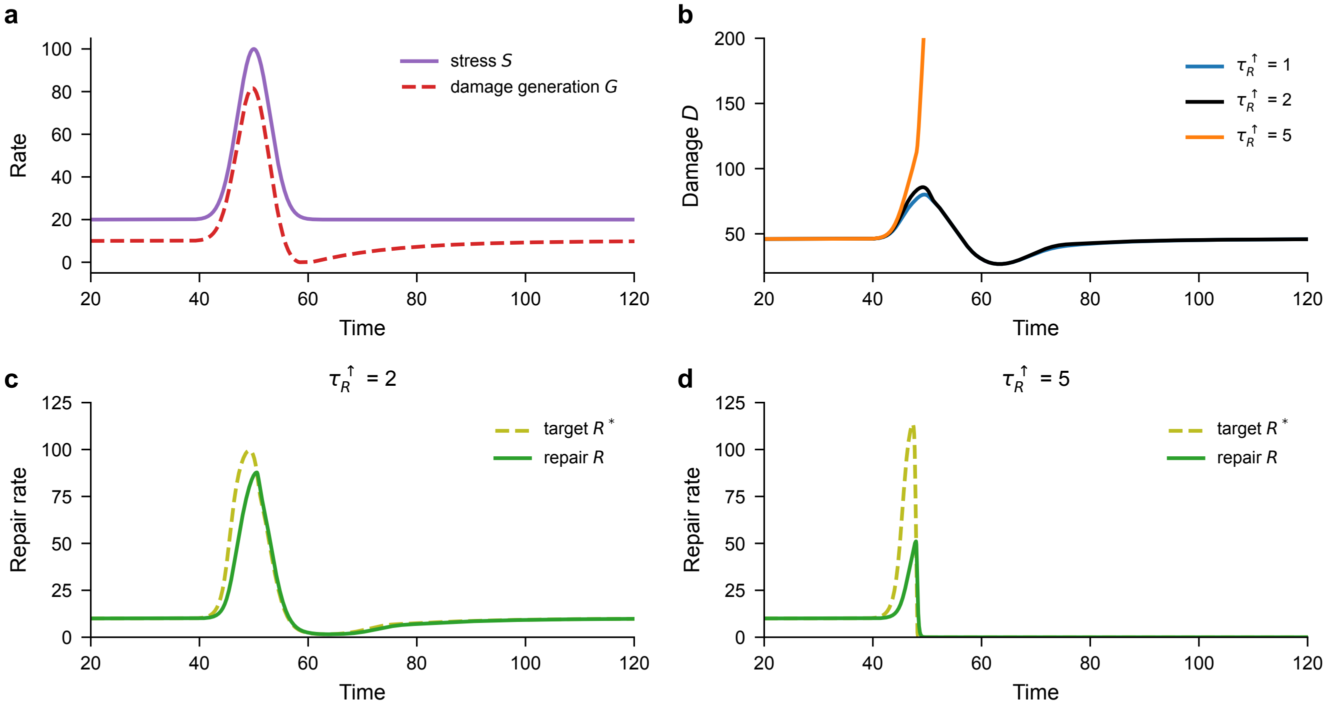

a
Rate
100
80
60
40
20
0
20 40 60 80 100 120
Time
stress $S$
damage generation $G$
b
Damage $D$
200
150
100
50
20 40 60 80 100 120
Time
$\tau_R^{\uparrow} = 1$
$\tau_R^{\uparrow} = 2$
$\tau_R^{\uparrow} = 5$
c
$\tau_R^{\uparrow} = 2$
Repair rate
125
100
75
50
25
0
20 40 60 80 100 120
Time
target $R^*$
repair $R$
d
$\tau_R^{\uparrow} = 5$
Repair rate
125
100
75
50
25
0
20 40 60 80 100 120
Time
target $R^*$
repair $R$

### figS7_events.pdf

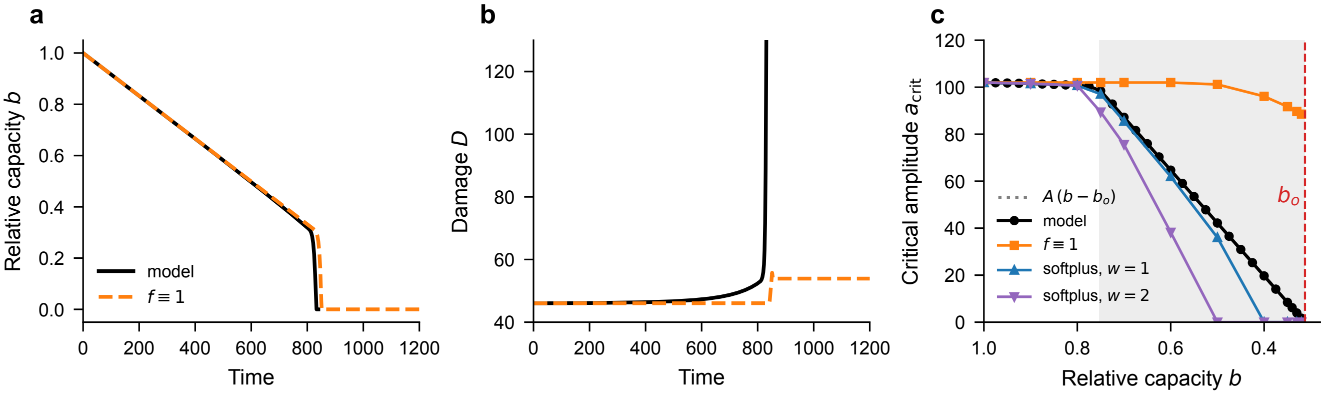

a
Relative capacity $b$
1.0
0.8
0.6
0.4
0.2
0.0
0 200 400 600 800 1000 1200
Time
model
$f \equiv 1$
b
Damage $D$
120
100
80
60
40
0 200 400 600 800 1000 1200
Time
c
Critical amplitude $a_{crit}$
120
100
80
60
40
20
0
1.0 0.8 0.6 0.4
Relative capacity $b$
$A(b - b_o)$
model
$f \equiv 1$
softplus, $w = 1$
softplus, $w = 2$
$b_o$

### figS_population.pdf

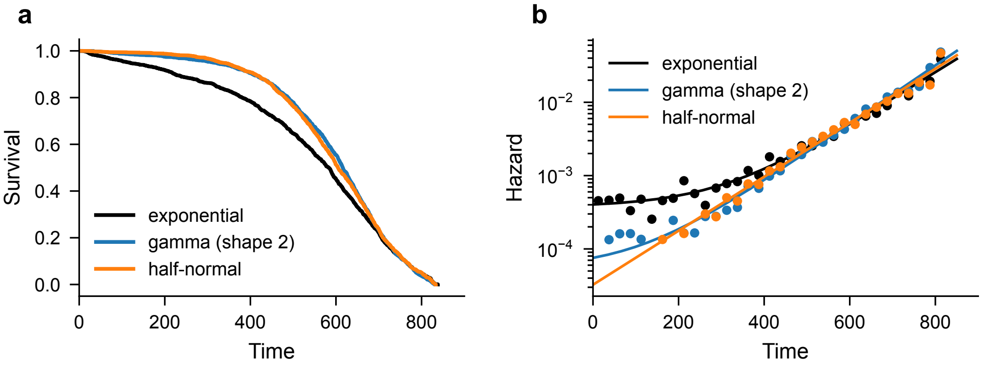

a
Survival
1.0
0.8
0.6
0.4
0.2
0.0
exponential
gamma (shape 2)
half-normal
0
200
400
600
800
Time
b
Hazard
$10^{-2}$
$10^{-3}$
$10^{-4}$
exponential
gamma (shape 2)
half-normal
0
200
400
600
800
Time

### figS_scaling.pdf

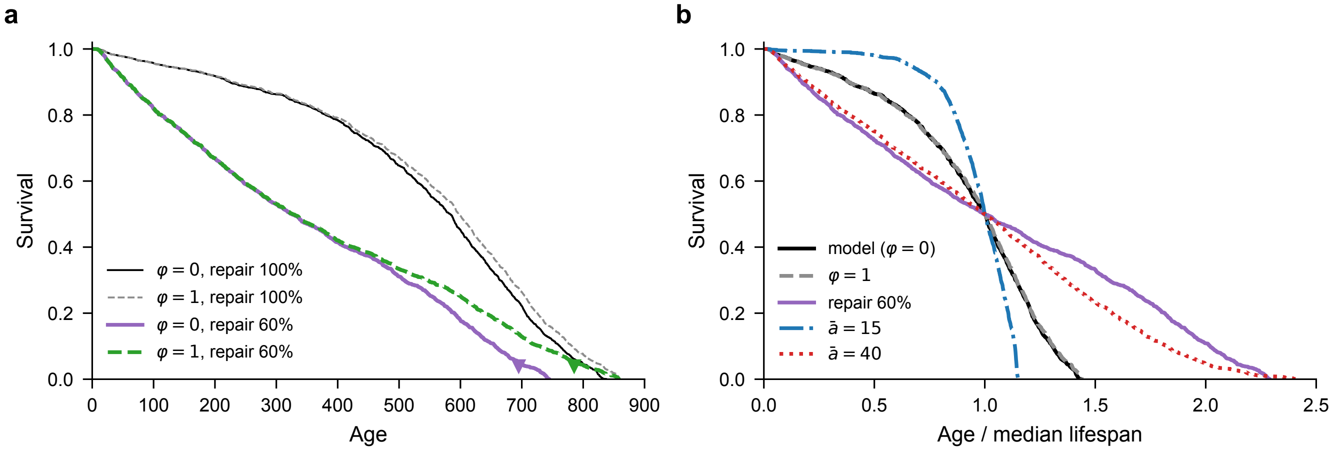

a
Survival
1.0
0.8
0.6
0.4
0.2
0.0
0 100 200 300 400 500 600 700 800 900
Age
$\varphi = 0$, repair 100%
$\varphi = 1$, repair 100%
$\varphi = 0$, repair 60%
$\varphi = 1$, repair 60%
b
Survival
1.0
0.8
0.6
0.4
0.2
0.0
0.0 0.5 1.0 1.5 2.0 2.5
Age / median lifespan
model ($\varphi = 0$)
$\varphi = 1$
repair 60%
$\bar{a} = 15$
$\bar{a} = 40$

### figS_tau.pdf

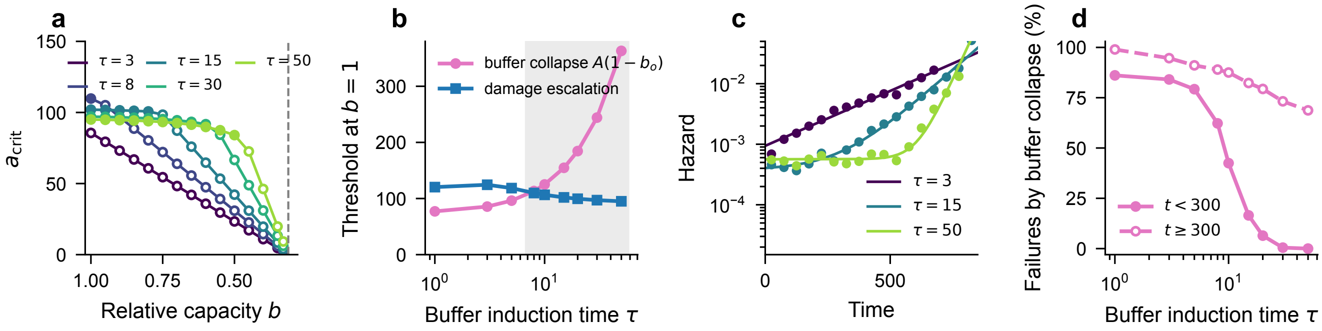

a
$a_{crit}$
150
100
50
0
1.00
0.75
0.50
Relative capacity $b$
$\tau = 3$
$\tau = 8$
$\tau = 15$
$\tau = 30$
$\tau = 50$
b
Threshold at $b = 1$
300
200
100
0
$10^0$
$10^1$
Buffer induction time $\tau$
buffer collapse $A(1 - b_o)$
damage escalation
c
Hazard
$10^{-2}$
$10^{-3}$
$10^{-4}$
0
500
Time
$\tau = 3$
$\tau = 15$
$\tau = 50$
d
Failures by buffer collapse (%)
100
75
50
25
0
$10^0$
$10^1$
Buffer induction time $\tau$
$t < 300$
$t \geq 300$

### figS_thresholds.pdf

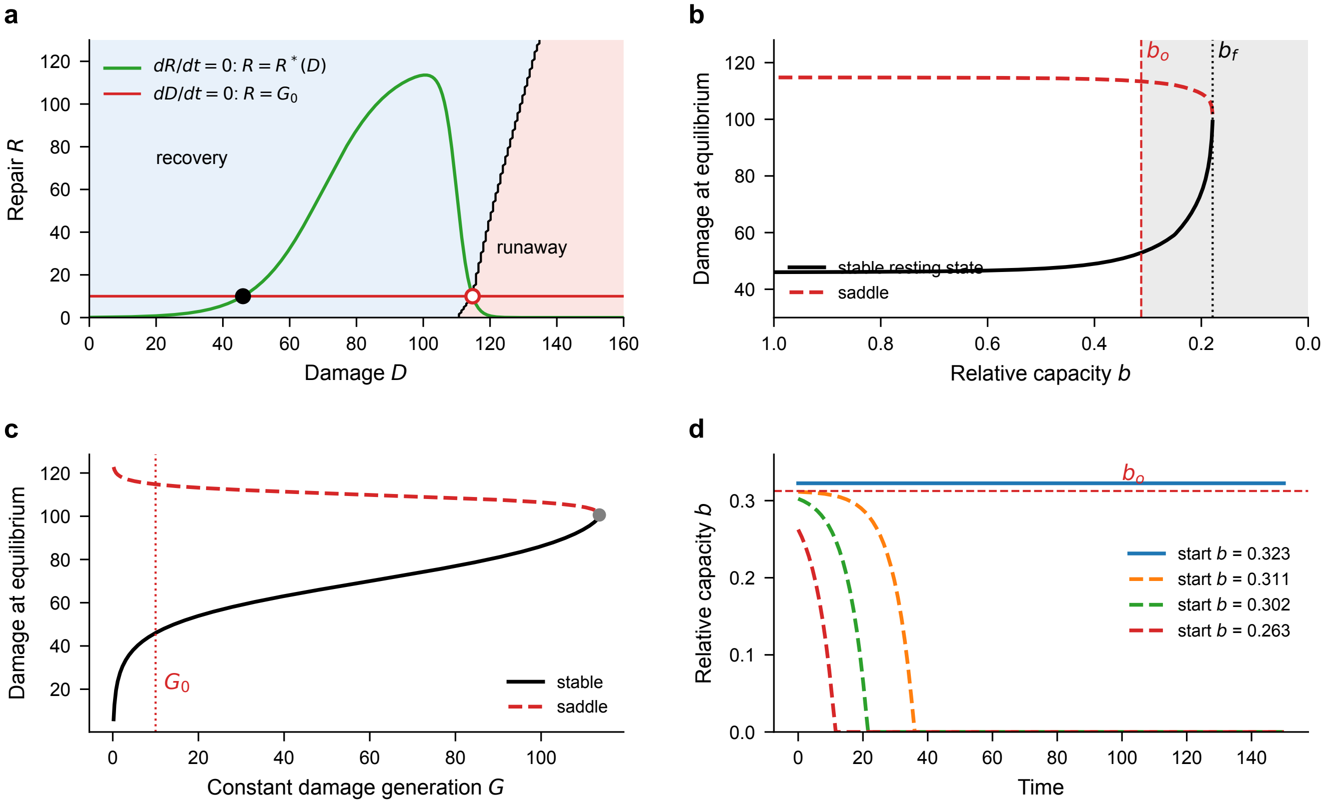


a
Repair $R$
0 20 40 60 80 100 120
$dR/dt = 0$: $R = R^*(D)$
$dD/dt = 0$: $R = G_0$
recovery
runaway
0 20 40 60 80 100 120 140 160
Damage $D$

b
Damage at equilibrium
40 60 80 100 120
$b_o$
$b_f$
stable resting state
saddle
1.0 0.8 0.6 0.4 0.2 0.0
Relative capacity $b$

c
Damage at equilibrium
20 40 60 80 100 120
$G_0$
stable
saddle
0 20 40 60 80 100
Constant damage generation $G$

d
Relative capacity $b$
0.0 0.1 0.2 0.3
$b_o$
start $b$ = 0.323
start $b$ = 0.311
start $b$ = 0.302
start $b$ = 0.263
0 20 40 60 80 100 120 140
Time
